# Marking-specific temporal dynamics of physiological color change in a cichlid fish

**DOI:** 10.64898/2026.12.22.776219

**Authors:** Jan Häge, Claudius F. Kratochwil

## Abstract

Fishes rearrange light-interacting organelles within their chromatophores to change their appearance within seconds. Such physiological color change serves predator avoidance via mechanisms such as camouflage but also social communication, and much of it acts on discrete melanic markings. These include stripes, bars and face markings, which are largely independent in their genetic basis, their evolution and their proposed functions. Whether their physiological control is equally independent is unknown, because color change is usually measured over the whole body or a single region, by manual scoring or at a few time points. Here, following four markings of the cichlid *Haplochromis sauvagei* at 10 frames per second through light after darkness, a sharply timed stimulus that fish experience on leaving shelter, we find that their control is independent only in part. Contrary to the expectation that fish generally pale in darkness, and that only the stripes would enhance in light, the face markings (iris, lachrymal stripe) emerged enhanced while the flank markings (stripes, bars) were faded. All markings typically began to respond within 2 s of light onset, but differed in direction, duration and phase number, with one phase in the stripes, two in the bars and three in the face markings. To our knowledge no such triphasic response has been described in a fish. The two face markings stayed coupled throughout, whereas the two flank markings coupled strongly only while both enhanced initially. State after darkness and response dynamics therefore differ between markings, pointing to corresponding differences in their physiological control.

**Summary statement:** Different melanic markings of a cichlid follow separate time courses in light after darkness, differing in direction, duration and in how they couple from phase to phase.

## INTRODUCTION

Physiological color change is the rapid, reversible redistribution of pigment-containing and light-reflecting organelles within chromatophores (Fujii, 2000) and is distinct from slower morphological color change, which alters chromatophore number and pigment content (Sugimoto, 2002). In fishes it serves anti-predatory functions via mechanisms such as camouflage, for example in flatfish (Ramachandran et al., 1996), but also social communication, for example in cichlid fishes (Baerends and Baerends-van Roon, 1950; Voss, 1980), and can be specialized, as when group-hunting striped marlin employ it to coordinate attacks (Burns et al., 2024). Physiological color change can be fast, with background matching in some flatfish completing within 2–8 s (Ramachandran et al., 1996). Such rapid changes are thought to be mainly under neural control, while slower responses over minutes or hours are often attributed to hormonal control (Fujii, 2000; Neill, 1940). Melanophores, the dark melanin-bearing pigment cells, are a prominent driver of physiological color change (Fujii, 2000). Dispersal of the melanin-containing melanosomes darkens a tissue, while their aggregation at the center of the cells makes them translucent, revealing the color of the underlying tissue (Nilsson Sköld et al., 2013). Different melanic markings of a fish can be enhanced (dispersed melanosomes) and faded (aggregated melanosomes) independently of one another (Baerends et al., 1986; Hulscher-Emeis, 1992; Muske and Fernald, 1987a). Whether that independence extends to how the markings are controlled over the course of a single response is poorly understood.

Cichlids are a species-rich family known for its diversity of color patterns (Fryer and Iles, 1972). Their melanic markings include vertical bars and horizontal stripes on the flank and several markings on the face, among them the lachrymal stripe, which in some species continues across the iris as the intraorbital stripe (Barel et al., 1977; Seehausen et al., 1999). The iris itself carries melanophores across its whole surface, a chromatophore population that has received little attention (Nilsson Sköld et al., 2013) and switches between several patterns in some cichlids (Baerends et al., 1986; Myrberg, 1965). Although all melanic markings arise from a higher density of melanophores (Hendrick et al., 2019), they seem to be independent in inheritance, genetic basis and development. Of the two major flank markings of cichlids, bars develop earlier than stripes (Kratochwil et al., 2022), both segregate independently in hybrid crosses of barred and striped species (Gerwin et al., 2021), and the gene *agrp2* controls stripe patterns without affecting bars (Kratochwil et al., 2018). The diversity and modularity of cichlid melanic markings make them a tractable system to study rapid color change.

Melanic markings in cichlids are involved in different behaviors and may correlate with different ecologies. Face markings such as the lachrymal stripe change during territorial behavior (Heiligenberg et al., 1972; Heller, 1981; Leong, 1969), the guarding of offspring (Fernald and Hirata, 1979; Heller, 1981) and spawning (Coeckelberghs, 1976), the enhanced state signaling aggression or intent to mate. On the flank, enhanced bars signal aggression (Baerends et al., 1986; Neil, 1984) and enhanced stripes social inferiority and defeat (Falter, 1987; Voss, 1980). Flank markings are also implicated in predator avoidance, with enhanced bars or grid-like patterns (both stripes and bars enhanced) linked to camouflage and hiding (Baldaccini, 1973; Fryer and Iles, 1972; Hulscher-Emeis, 1992) and enhanced stripes to fleeing and movement in open water (Baerends et al., 1986; Barlow, 1974; Hulscher-Emeis, 1992), where they may hinder tracking of fish moving in groups (Hogan et al., 2016). The exceptions to these associations (Baldaccini, 1973; Baylis, 1974; Hurd, 1997) could show how a marking is linked to its functions and why species differ.

Observation has suggested both independent regulation of markings and correlations between them. In *Astatotilapia burtoni*, melanic markings can fade and enhance independently of each other, and were reported to change at different speeds (Fernald, 1977; Muske and Fernald, 1987a). In contrast, in *Chromidotilapia guentheri*, full enhancement of the two flank markings seems incompatible: bars and stripes can appear together, but only if neither is at full intensity (Baerends et al., 1986). In *Tilapia zillii*, bars and stripes are also seen together on occasion, but only with enhanced markings on the head (Hulscher-Emeis, 1992). Despite these observations, there has not been a quantitative, time-resolved analysis of how color change unfolds across different markings.

To establish a baseline for color change dynamics across traits we selected a stimulus that is expected to reliably evoke a stereotypic color change response from a common starting state. The return of light after darkness is such a stimulus. Fish generally pale in darkness (Brown, 1936; Parker and Lanchner, 1922; Wykes, 1937) although with some exceptions (Gibson, 1968; Tomita, 1938; von Frisch, 1911) and variation between species in the degree of paling (Burton et al., 1991; Danielson, 1938; Khokhar, 1971). Most importantly, darkness is an unambiguous condition that should bring a fish to a reproducible species-specific starting state, whether completely pale or not, followed by a transition to the light-adapted state. It also resembles a situation common for fish of structured habitats such as rocky shores or coral reefs, the change in light when retreating into and emerging from dark shelter.

Here, we study this response in the rock-dwelling cichlid *Haplochromis sauvagei* (Pfeffer, 1896), endemic to Lake Victoria. The species is suitable because it has several melanic markings, horizontal stripes and vertical bars on the flank and the lachrymal stripe and iris on the head (Fig. 1A), and because its color change is elicited by both social and environmental stimuli (J.H., unpublished observations; Fig. 1B). It also depends on rocky substrate as a habitat (Seehausen and Bouton, 1998) and, like other cichlids, for shelter (Markert and Arnegard, 2007). Because fish are generally expected to pale in darkness (Brown, 1936), we expected all markings to be faded after darkness and only the stripe to be enhanced once the fish had adapted to the light, the default state of our laboratory population (Fig. 1B). We measured the intensity of four markings (stripe, bars, lachrymal stripe and iris) at high temporal resolution and tested (i) whether their states after darkness and after light match these expectations, whether they differ (ii) in the direction and timing (onset and duration) of their first change and (iii) in how the response continues. We then (iv) asked whether the markings change together or independently. Finally, we asked (v) whether single fish depart consistently from the typical response, and whether an intraorbital stripe paler than the rest of the iris, which we had occasionally observed in the housing aquaria, also occurs during this response.

**Figure 1.**
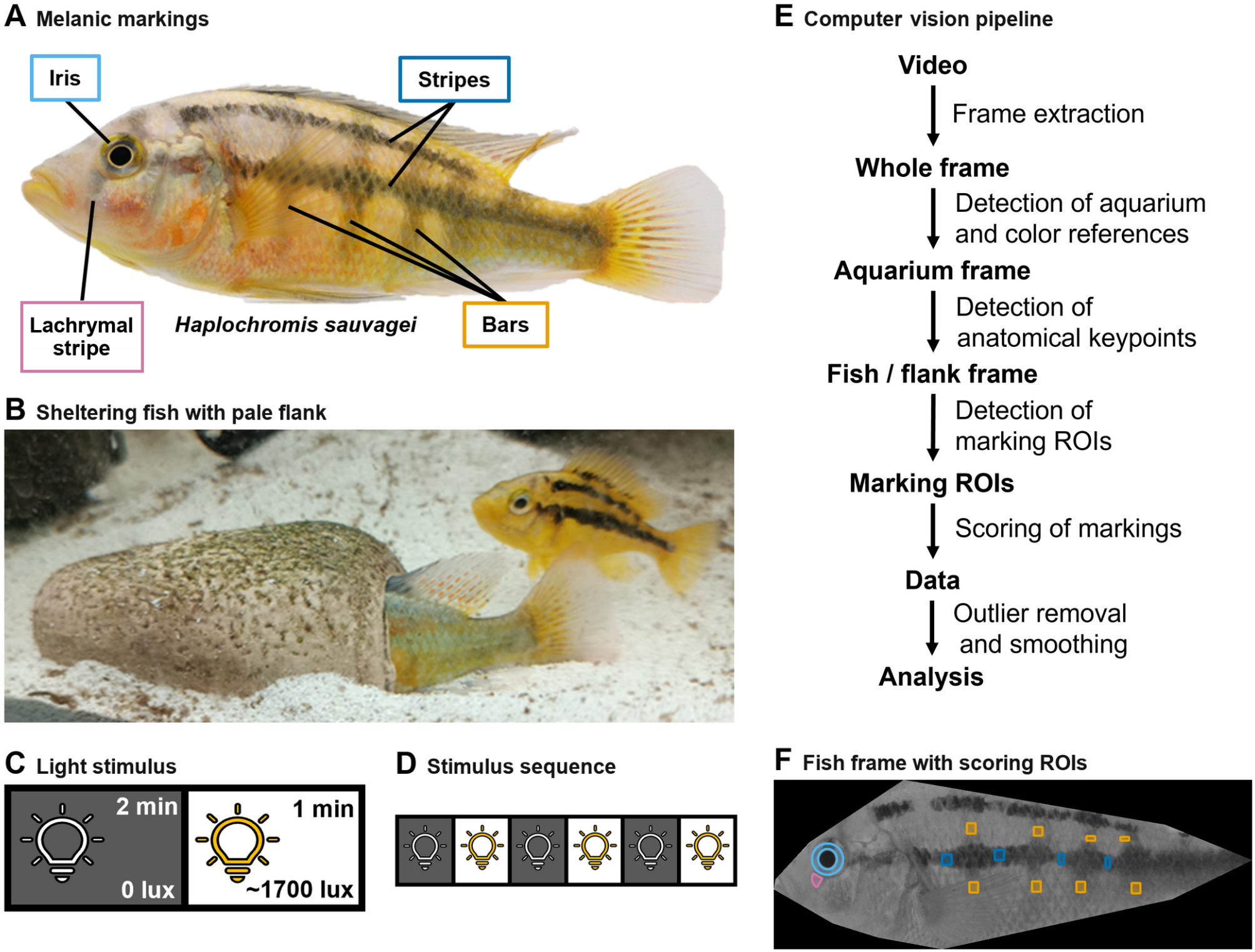
Overview of the melanic markings, the experimental paradigm and the computer vision quantification pipeline. (A) Melanic markings of *Haplochromis sauvagei* quantified in the study: stripes (only the mid-lateral stripe was scored), bars, iris, lachrymal stripe. (B) An *H. sauvagei* with only its anterior half inside a shelter, showing a pale posterior flank; the second fish, outside the shelter, shows the default state observed in the housing aquarium: enhanced stripes. (C) Light stimulus: color change was analyzed during the light period (1719 ± 125 lux; dark period ≤ 0.01 lux; Table S1). (D) Stimulus sequence in the light stimulus experiment. (E) Computer vision pipeline (Methods). (F) Exemplary fish frame with the scored ROIs highlighted (colored by marking as in A); ROIs left out by position are not drawn (Methods; Fig. S4).

## MATERIALS AND METHODS

### Experimental animals and housing conditions

For this study we used a laboratory population of *Haplochromis sauvagei* (Pfeffer, 1896). Fish were kept in 230-liter aquaria with water parameters maintained in the optimal range (Kratochwil et al., 2023). Fish were adults, about 19–25 months old and 6.4–9.5 cm in standard length (Fig. S1), and were tagged with passive integrated transponder tags (Mini HPT8, Biomark, Boise, ID, USA). Sex was assigned based on sex-specific coloration (Fig. S1). Our dataset included 9 females, 17 males and 3 fish for which we conservatively recorded the sex as unknown. Captive breeding and experiments were done following international standards and were approved by the Laboratory Animal Centre of the University of Helsinki and/or the National Animal Experiment Board in Finland (license numbers ESAVI/5416/2021, ESAVI/23461/2023, ESAVI/12549/2024, ESAVI/25278/2023, and ESAVI/2790/2024).

### Experimental setup

Three setups built from aluminum profiles (Fig. S2) were used in parallel. Fish were held individually in small plexiglass aquaria (Photariums, Wild Fish Conservancy, Duvall, WA, USA) of 15.9 × 12.7 × 3.2 cm (width × height × depth). One OAK-D-Lite-AF camera (Luxonis, Broomfield, CO, USA) faced each lateral side (Fig. S2A,C). Each setup was isolated from the room by plastic panels and dark tarps, with interior walls lined in white cardstock for a uniform background. Two LED under-cabinet lights (DAL1034, DA LIGHT, China) provided neutral white illumination (4000 K, 450 lm) vertically downward from above, through diffuser fabric for evenness (Fig. S2B). The aquaria and guide rails carried ArUco tags (Garrido-Jurado et al., 2014), used to locate the aquarium and the color references, and color references cut from photography background PVC sheets.

### Light stimulus and recording procedure

Recording and the lighting sequence were run from Raspberry Pi 5 computers (Raspberry Pi Ltd, Cambridge, UK) by custom Python scripts. At the start of every recording the scripts fixed the camera settings, exposure 5 ms, ISO 100, white balance 3800 K and focus, with denoising and sharpening disabled. Video from the color camera (3840 × 2160 px, 10 frames s^−1^) was hardware-encoded on-chip and written as Motion JPEG (quality 95) without re-encoding (Supplementary Materials and Methods, ‘Video capture chain’). Each recording day began and ended with calibration videos of a standardized color reference target (ColorChecker Classic, Calibrite, Wilmington, DE, USA). Fish were caught individually, identified by their tag and placed in aquaria filled with filtered water from their own housing aquarium. All handling was done under dim light (approximately 0.5 to 5 lux), and the condition the fish experienced for several seconds between transfer into the setup and the start of recording was darkness. During the recording a relay switched the lights in a fixed sequence of dark, light, dark, light, dark, light, with dark periods of 2 min and light periods of 1 min (Fig. 1C,D). The third light period stayed on longer, until the recording ended, and all traces were analyzed over the first 60 s of light. Light intensity was measured for each of the six cameras at five positions across the aquarium (Table S1). Mean intensity was 1719 ± 125 lux (mean ± s.d., 30 readings) in the light period and at the meter’s resolution in the dark (≤ 0.01 lux; Table S1). Each fish was filmed on up to six recording days, one week apart, in the afternoon. A session produced one video per camera side covering all three light periods. The two sides were scored separately and merged afterwards, and one light period, quantified from both sides, is referred to as a recording.

### Computer vision pipeline

The pipeline runs in six stages (Fig. 1E,F) and consists of a set of custom Python scripts using OpenCV (Bradski, 2000) and DeepLabCut (Mathis et al., 2018); keypoint detection and scoring were run on the Roihu supercomputer (CSC, Finland; DeepLabCut 2.3.11 with TensorFlow 2.12), the further processing and the statistics locally. The code is archived on Zenodo (https://doi.org/10.5281/zenodo.25052919) and available on GitHub (https://github.com/JanHaege/fish-melanic-marking-quantification), and implementation details are given under the same stage headings in Supplementary Materials and Methods.

#### Stage 1, extraction of frames

Each video was cut into three files, one per light period, each with a margin of dark-period frames before light onset, and the frames were decoded and indexed by fish, camera side and light period. Cuts copied the original Motion JPEG frames without re-encoding.

#### Stage 2, cropping to the aquarium

Frames were cropped to the aquarium using the ArUco tags mounted on it (OpenCV ArUco module, dictionary DICT_4X4_50), which also locate the color references, with manual annotation as a fallback where tags were undetectable.

#### Stage 3, cropping to body and flank

Thirteen anatomical keypoints (Fig. S3A) were detected on half-size copies of the frames with two DeepLabCut networks (ResNet-50 backbone; Mathis et al., 2018) each built from 558 annotated frames from a different set of fish (19 of our 29 fish contributed frames, each to one network only). Where their predictions lay within 10% of the eye–peduncle length of each other they were averaged, weighted toward the one closer to the position expected by a Procrustes shape model; where they lay further apart, only the closer one was kept (Fig. S3B; Gower, 1975). Implausible jumps were removed, and short gaps were filled by copying the nearest detection or by optical-flow tracking (Bouguet, 2000; Lucas and Kanade, 1981). The few keypoints still missing were predicted from the others with the shape model (the final fallback), and implausible crops were rejected. Together these fallbacks affected under 1% of frames (Supplementary Materials and Methods). Orientation was standardized with the head to the left and the eye–peduncle axis horizontal, and two images were cropped per frame, the body without fins and the lateral flank, with pixels outside the outline masked black.

#### Stage 4, scoring of the markings

Four melanic markings were scored, the mid-lateral stripe and the bars on the flank and the iris and the lachrymal stripe on the face, together with a region of flank outside the markings (the flank control). All scoring was on 8-bit grayscale images (full-resolution frames converted from color to luma, ITU-R BT.601), as the mean pixel intensity within a region of interest (ROI). Only the mid-lateral stripe was scored, because the dorsolateral stripe of *H. sauvagei* is thin and often interrupted and follows the mid-lateral stripe closely (Pearson *r* over time, median over recordings 0.99; Supplementary Materials and Methods, ‘Flank markings: ROI placement’).

Flank ROIs were placed in rectangular fields arranged from anterior to posterior along the flank, alternately centered on a bar and between two bars. Each field was centered vertically on the stripe, on a stripe line found in each frame, and consisted of three stacked search areas, above, on and below the stripe. A field on a bar held a bar ROI above and below the stripe. A field between bars held a stripe ROI on the stripe line, with a flank-control ROI (unmarked skin) above and below it. Within its search area, each ROI started at half the area’s size and was moved to the position that was darkest (marking) or palest (flank control) and at the same time most uniform (lowest standard deviation of its pixels), and was then enlarged up to 1.5-fold where it stayed uniform. The search for darkness or paleness centers the ROI on the marking or on unmarked skin, and the uniformity criterion keeps it off boundaries and small very dark or pale spots. ROIs at three positions where a neighboring marking would contaminate the measurement were excluded (Fig. S4; Supplementary Materials and Methods, ‘Flank markings: ROI exclusion by position’). A flank marking’s value in a frame was the mean over its ROI positions, using positions scored in at least 90% of a camera side’s frames (Supplementary Materials and Methods, ‘Flank markings: marking values’).

On the face, the pupil was located near the eye keypoint by its rim, as the ellipse along which the image changed from dark to pale in as many directions as possible. Its long axis (the longest diameter of the ellipse) was limited to within about 15% of the recording’s median to exclude implausible detections, because cichlid pupils do not constrict in light (Kröger et al., 1999). Its short axis could be as small as half the long axis, because a pupil turned away from the camera is imaged narrower. Frames were also left out when the dark-to-pale step at the pupil’s edge (at least 8 gray levels for full weight) was missing over more than a quarter of its circumference, a sign of obscuration which happened occasionally due to a forward-facing pectoral fin. The iris was taken as the ring between 1.05 times this ellipse and a concentric circle of 1.73 times the pupil’s mean radius (the geometric mean of its half-axes). The lachrymal stripe was measured within a quarter circle below the eye, its corner at the back and its straight upper edge at right angles to the line along which the stripe runs from the pupil, with its distance from the pupil and its size scaled to the head (Supplementary Materials and Methods, ‘Face markings: pupil, iris and lachrymal stripe’). The lachrymal stripe continues across the iris in the form of the intraorbital stripe (Barel et al., 1977). It was scored as two opposed 90° wedges of the iris ring centered on an axis tilted 15° from the dorsoventral axis, along the course of the stripe, at the same angles for every fish, and the rest of the iris as the two remaining wedges (Fig. S5). Both parts followed the same time course (Pearson *r* over time within each fish, median over fish 0.99; Fig. S5B,C), so we report the whole ring as the iris. We also compared the two parts in each fish and between the sexes (Fig. S5D).

#### Stage 5, standardized marking intensity

Each marking was standardized against its own color references. To do so, the gray levels of the marking (M) and of the white (W) and black (B) references were first inverted (255 − raw), with W and B averaged over the light period of each camera side. The marking was then expressed as a fraction of the white-to-black span (marking minus white reference, divided by black minus white reference) and mapped linearly onto marking intensity I, defined as inverted CIE 1976 lightness (100 − L*; dimensionless, 0–100; CIE, Commission Internationale de l’Éclairage), calibrated to the ColorChecker-measured lightness of the white and black color-reference cards, measured as L* = 97.01 and 27.80 (Fig. S6B; luminous reflectance 92.5% and 5.4%). The two cards therefore have intensities I_W = 2.99 and I_B = 72.20 (Eqn 1). Because the camera response is linear in L* (Fig. S6A), linear interpolation between the white and black cards yields L* directly.

From marking intensity we derived marking contrast C, the distance of each marking above the flank control in the same frame (Eqn 2), and the anchored marking intensity A, for which only the flank control’s deviation from its own median over the recording is subtracted from the marking (Eqn 3, in which the tilde marks that median; subscripts M and FC for the marking and the flank control). A is therefore marking contrast plus a constant per recording, so it changes over time exactly as marking contrast does but stays at the marking’s own level. Both remove brightness changes shared by the whole fish, such as the vertical-position effect described below. The anchored marking intensity was used for the time courses and marking contrast where the level relative to the flank control matters.

Frame assembly and the alignment of the two camera sides at light onset are described in Supplementary Materials and Methods, ‘Frame assembly and alignment’.

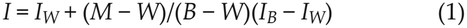

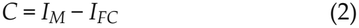

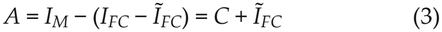

#### Stage 6, signal processing and response quantification

Each camera side was first cleaned of outliers (frames more than a modified z-score of 2.5 and at least 1 unit from the local baseline, a median over camera sides and traces of 4.5% of frames). The two sides were then combined after removing the constant offset between them (the median of the offsets in consecutive 100-frame windows), estimated from frames reliable on both sides (Supplementary Materials and Methods, ‘Outlier removal and side combination’). Between-side offsets were modest (absolute offset, median over all traces 2.3 units). To remove frame-to-frame noise from keypoint detection and ROI placement while keeping the shape of the response, the combined trace was smoothed by a Kalman filter (Kalman, 1960) with a backward smoother (Rauch–Tung–Striebel; Rauch et al., 1965) and then under a smoothness penalty (Supplementary Materials and Methods, ‘Trace smoothing’). The per-frame slope is the time derivative of the smoothed trace, itself smoothed with a Savitzky–Golay filter over 2.1 s.

Measured intensity also depends on the height of the fish in the aquarium, fish reading paler the lower they are, because light reflected from the brightly lit floor of the setup adds to the lower part of the frame (Fig. S7C,D). Fish sank at light onset in 97% of recordings, as other fishes do when suddenly illuminated in darkness (Bui et al., 2013; Reebs, 2002), mostly only slightly (median over recordings 0.3 cm within the first 2 s), and those that sank by at least 0.5 cm read about 1.5 units (100 − L*) paler over the first 2 s (median over recordings, flank control and bars), enough to be detected as a change in some traces. We therefore tracked the vertical position of the fish in every frame and corrected every marking with the flank control of the same recording (anchored marking intensity, Eqn 3), which works because the flank control changes little within a recording (s.d. over time, median over recordings 0.61 units), so what it does show is mostly shared with the markings (Supplementary Materials and Methods, ‘Vertical-position effect and its correction’). Because sinking makes a marking read paler, it can produce false fades; all tests were therefore also run on the uncorrected traces (sensitivity check iv below; Fig. S7F). To assess how reliably the stimulus elicited color change, we counted recordings in which the range (maximum minus minimum) of at least one marking’s corrected trace over the light period was more than three times that of the flank control.

Traces were then segmented into high- and low-slope periods using a per-marking slope threshold, the knee of that marking’s slope distribution (found using the Kneedle method as implemented in the kneed package, 0.8.5; Satopaa et al., 2011), taken as the middle of the range of slopes over which the bend of the distribution was within 1% of its sharpest, and estimated on frames free of movement bursts, without recordings in which such bursts made up at least 15% of frames, and re-estimated for the corrected traces, since the correction lowers slopes (Supplementary Materials and Methods, ‘Slope thresholds and movement exclusion’). Because the smoothing spreads a change over time, absolute start times are approximate (Supplementary Materials and Methods, ‘Trace smoothing’). Because a single threshold captures only the steepest part of a response, each change episode was delimited by slope hysteresis in the manner of a Schmitt trigger. A segment was detected where the signed slope exceeded the knee, then grown outward in both directions while the slope kept its direction and stayed at or above half the knee. The knee thus marks the steep core of a change episode and the half-knee its transition to the surrounding plateau or change point. From the first change episode per recording we extracted the direction, start time, magnitude (the difference between its last and its first frame) and duration (from its first to its last frame). The turning points marked on the exemplary recording (Fig. 2) are the lowest and highest points of its processed curves, and the end of the stable state is the last time the stripe was within 1 unit of its mean level over 40–50 s.

**Figure 2.**
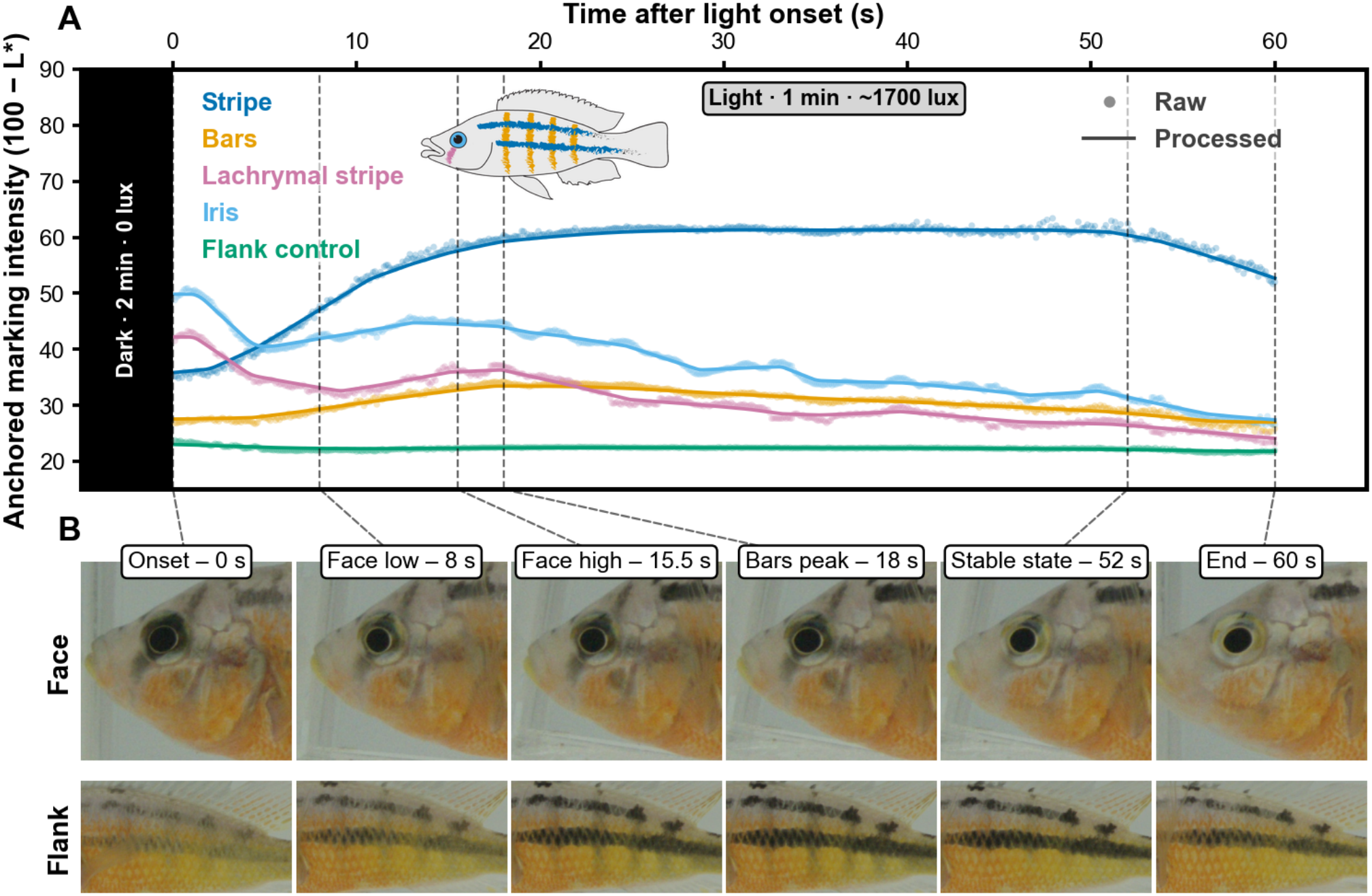
Exemplary response to light stimulus after darkness of *Haplochromis sauvagei*. (A) Time series of anchored marking intensity (Eqn 3; the flank control, the reference for the correction, as measured) during the response to light after darkness. Points, raw values (averaged across body sides); lines, processed curves (after outlier removal and smoothing; Methods). (B) Images of the fish’s face and flank at the moments at which the response changed course (onset; lowest and highest point of the face markings; peak of the bars; stable state before the late fade of the stripe; end of the light period); dashed lines connect each image to its time in A. The flank control remains stable throughout. The late fade of the stripe is not part of the average response (Fig. 4A).

### Validation of the measurement

The scale, the cameras, the setups and the flank control were each checked. The scale has an independent reference, the gray reference card that sits beside the white and black cards in every recording but is not used in the standardization, and the scale places it within 0.1 L* of its calibrated value. The white and black cards bracket the pooled range of the markings, and the camera response is linear across it (Fig. S6A,C). Systematic offsets between cameras and between setups are small (flank control: s.d. of the mean level per camera 1.7 units, per setup 1.4 units). The first is removed when the two sides are combined, and the second is randomized, because fish were not tied to a setup. The flank control’s level differed between fish, with body size and sex (Supplementary Materials and Methods), but was stable within a fish: between its two sides, filmed by different cameras (Pearson *r* of the mean level per fish 0.96, n = 29 fish), and between recording days, on which fish changed setups (s.d. of the daily means per fish, median over fish 1.4 units). Procedures and full results are given in Supplementary Materials and Methods, ‘Validation of the measurement’ (Fig. S6).

Even on a fully paled fish a small positive marking contrast remains, because the marking ROIs are placed on the darkest skin and the flank-control ROIs on the palest. We measured this paling floor at 2.5 units (Fig. S8; Supplementary Materials and Methods, ‘Validation of the measurement’) and therefore treat a flank marking as fully pale when it lies within this distance of the flank control. The floor arises from the flank scoring and does not apply to the face markings, for which only the distance above the flank control is reported.

### General statistical procedure

Tests were run in Python 3.9.18 with SciPy 1.11.3 (Virtanen et al., 2020) and statsmodels 0.14.0 (Seabold and Perktold, 2010). The unit of replication is the individual fish (*n* = 29). Rank-based tests were used throughout, because per-fish values were often not normally distributed. Within each family of tests (the four markings, or the six pairs of markings), *P* values were adjusted by the Holm–Bonferroni method (Holm, 1979) and significance assessed at α = 0.05. Each fish contributed 6–18 recordings (median 18; 477 in total). A fish entered a test of a marking only with at least 3 recordings contributing to it.

### Marking state after darkness and at the end of the light period

For each recording we took the marking’s distance above the flank control in the same frame, in the first frame of the processed trace, taken as the state after darkness, and in the last (60 s). The median over each fish’s recordings entered a two-sided Wilcoxon signed-rank test per marking. For the stripe and bars, we also report the share of recordings in which the marking was fully pale, that is within the paling floor of the flank control (Fig. S8). The face markings have no such floor, so for them only the distance is given. A marking is described as close to pale when it lies within 5 units of that level (the paling floor on the flank, the flank control on the face), about twice the range of the flank control over a recording (highest minus lowest value, median over recordings 2.4 units).

### First-change-episode metrics (direction, onset, duration)

The four melanic markings were compared using the first change episode per recording, where one was present, as delimited by the hysteresis rule above. The flank control served as the reference for the anchored marking intensity, not as a tested marking. Three properties were compared, with the fish as the unit: response direction, the fraction of a fish’s responding recordings in which the marking enhanced rather than faded; response onset, the median start time of the first change episode; and response duration, its median duration. We set no minimum size for first change episodes, although small episodes can arise from movement or measurement noise (see the sensitivity checks below). The markings were compared as repeated measures, with a Friedman test (fish as blocks; fish with a value for every marking) followed by two-sided pairwise Wilcoxon signed-rank tests paired by fish. For each marking we also tested whether its direction departed from the no-bias expectation of 0.5 with a two-sided sign test.

### Directional phases in marking trajectories

Directional phases were derived per marking from the signed slopes of the average corrected marking-intensity curves (each fish’s recordings averaged first, then the fish), with average and slope curves Savitzky–Golay-smoothed over 2.1 s, the window used for the slopes of individual recordings. Phases were segmented by a per-marking slope hysteresis rule, detected wherever the average absolute slope exceeded a core threshold and extended outward to where it fell below an edge threshold or reversed sign, with thresholds scaled to the 95th percentile of the absolute slope of the marking’s average curve at 0.30× and 0.10× of it (stripe 0.18 and 0.06, bars 0.10 and 0.03, lachrymal stripe 0.12 and 0.04, iris 0.13 and 0.04 units s^−1^). Candidate phases spanning fewer than 5 frames were discarded.

Per frame and per recording, direction agreement was scored as whether the sign of that recording’s slope matched the sign of the average slope, then averaged over all frames of the phase and pooled across each fish’s recordings, so a fish’s value is the share of its frames within the phase that moved in the phase’s direction (1, all frames; 0.5, chance). These fish-level values were tested against chance with two-sided Wilcoxon signed-rank tests (Holm-corrected across the nine directional phases), and phases not significantly above chance were classified as non-directional. Because the phases were derived from the same fish that were tested, the tests were repeated with each fish’s phases derived from the average of the other fish.

### Coupling between markings during directional phases

Coupling was measured with a concordance coefficient (ρc) adapted from Lin’s concordance correlation coefficient (Lin, 1989), which is amplitude-aware as well as correlation-based. Positive values mean the two markings changed in the same direction at the same time and negative values that they changed in opposite directions. To compare markings with different intensity ranges, ρc was computed on the corrected traces, each marking divided by the range (maximum minus minimum) of its average curve over all fish, per recording and per frame in a 5-s sliding window with values mean-centered within the window, excluding frames within movement bursts. A window was used only if at least 25 of its 51 frames remained (9% of windows were left out).

Coupling was compared per marking pair within the directional phases of the marking of the pair with more phases (for the lachrymal stripe and iris, which have three each, those of the lachrymal stripe), summarized per recording per phase as the median ρc and then as the median across a fish’s recordings, giving one value per fish per phase. The per-fish medians were tested against 0 with two-sided Wilcoxon signed-rank tests (Holm-corrected across the 17 pair × phase tests).

### Sensitivity checks

Four sensitivity checks repeated all tests, each replacing one choice of the analysis by an alternative, one check at a time, to address one possible source of error. (i) Handling: without the first light period of each session, whose darkness followed handling in dim light rather than a light period. (ii) Movement: without recordings with frequent movement bursts. (iii) What counts as a change episode: without first change episodes smaller than the paling floor (2.5 units), and with the slope thresholds at the lower and at the upper end of the range from whose middle they were taken; both affect only the first-episode tests. (iv) The correction for vertical position: on the uncorrected traces, without the recordings in which the fish moved vertically by at least 0.5 cm within 2 s during the first 10 s of light (266 of 477 recordings kept), because on uncorrected traces sinking makes every marking read paler. Because sinking can produce false fades, the direction test was also run on the uncorrected traces of all recordings (Fig. S7F). The main results held in every check. Table S2 gives every test in every check, and the results that changed statistical significance are stated in the Results (Supplementary Materials and Methods, ‘Validation and sensitivity checks’).

### Use of AI tools

Claude (Anthropic, San Francisco, CA, USA), used through Claude Code, and GitHub Copilot (GitHub, San Francisco, CA, USA), used in Visual Studio Code (Microsoft, Redmond, WA, USA), assisted in writing and debugging analysis code, in generating data plots and figure layouts from the primary data, and in editing the manuscript text beyond simple language editing. No AI tool generated or altered the content of images representing primary data, and code written with AI assistance was used only for standard processing of photographs and video frames. Anatomical keypoints were detected with DeepLabCut, a deep-learning pose-estimation tool (see Computer vision pipeline). All AI-assisted output was checked by the authors, who take full responsibility for the content of this article.

## RESULTS

### Light after darkness triggers visible changes in all melanic markings

We expected darkness to return each fish to a pale color state, and light after darkness to induce color change as the fish adapts to the light. We therefore recorded fish for the first minute of light after two minutes in darkness. In 95% of recordings, the range of at least one marking over the light period was more than three times that of the flank control, so the stimulus reliably elicited color change. We compared what we saw in the recordings with the pipeline’s traces, which track the intensity of each marking frame by frame. One exemplary sequence (Fig. 2; Movie 1) illustrates the directional phases found in the average over all fish (Fig. 3A). Fig. 2B shows images from the moments the response changed course. Contrary to the expectation that all markings would be faded after two minutes of darkness, the fish emerged with enhanced face markings (iris, lachrymal stripe) and faded flank markings (stripe, bars) (Fig. 2B, onset). The face markings faded within the first seconds and reversed at about 8 s (face low) and again at about 15.5 s (face high), while the flank markings enhanced, the stripe from about 1 s and the bars from about 4 s. The bars faded again after about 18 s (bars peak), whereas the stripe then changed little from about 25 s to about 52 s, a stable state while the other markings kept fading ever more slowly (stable state). The late fade of the stripe after that accompanies movement of the fish and is specific to this recording (Fig. 2A). Thus, even in a single recording the four markings follow visibly different time courses, resolved by measuring each marking separately at high time resolution.

**Figure 3.**
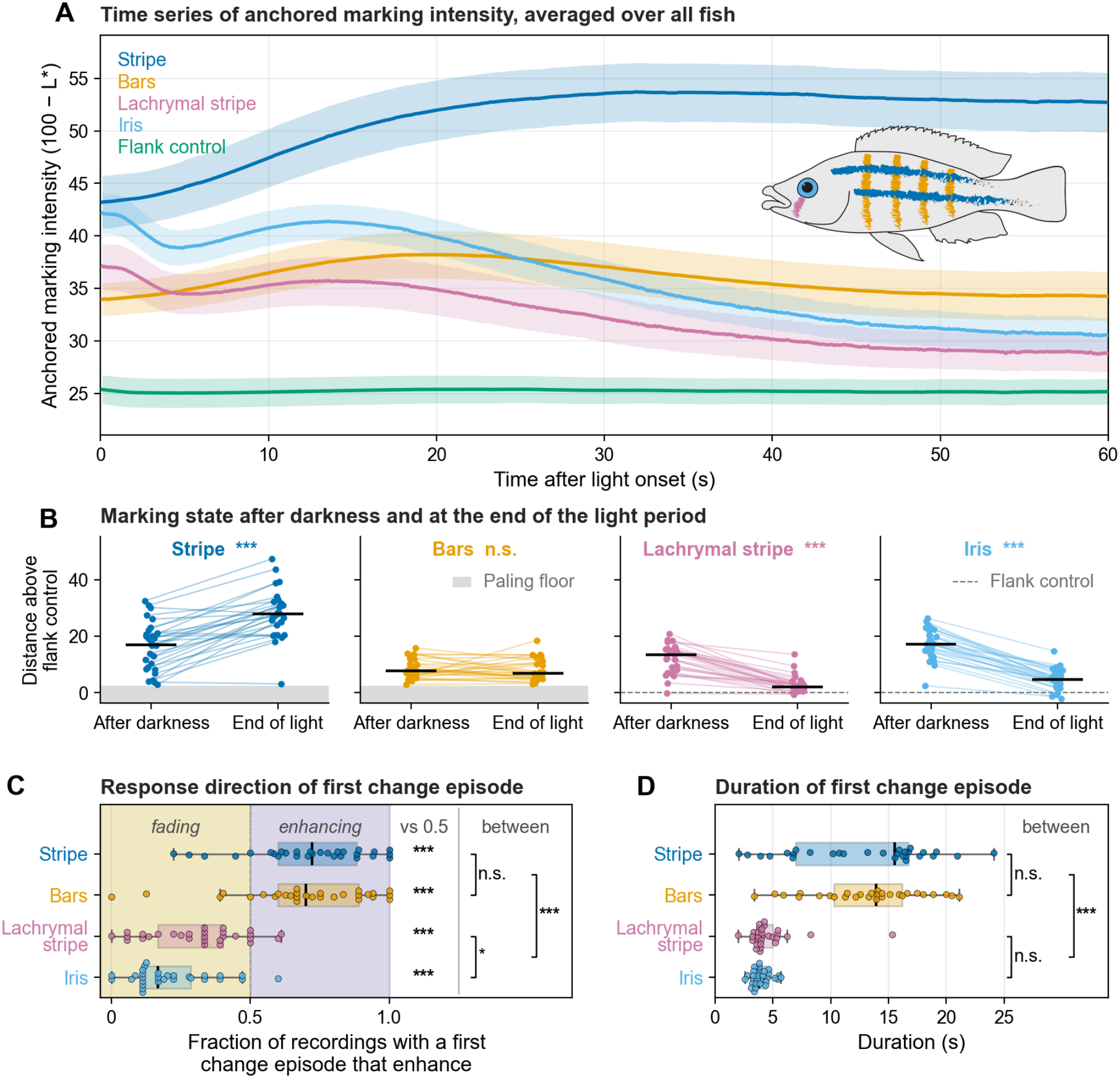
Average response to light after darkness, marking state and first change episodes per marking. (A) Mean anchored marking intensity over fish (Eqn 3; ±95% CI over fish shaded; 477 recordings, 29 fish) per marking; the flank control is shown as measured. (B) Marking contrast (Eqn 2) directly after darkness and at the end of the light period (median over each fish’s recordings; lines connect the same fish; black bars, median over fish). Gray band (stripe, bars): the paling floor (Fig. S8); dashed line in the face panels, flank-control level. Significance in B: Wilcoxon signed-rank tests (Holm-corrected). (C) Response direction of first change episodes. (D) Duration (s) of first change episodes. In C and D, boxes show the median and interquartile range across fish (whiskers, most extreme values within 1.5× IQR); each point is one fish (29 fish): the fraction of its first change episodes that enhance (C) or their median duration (D). Brackets: pairwise Wilcoxon signed-rank tests paired by fish (Holm-corrected) within flank, within face and, pooled, for the four flank–face pairs (least significant shown). ‘vs 0.5’ in C: sign test against no directional bias (Holm-corrected). *P < 0.05, **P < 0.01, ***P < 0.001; n.s., not significant; full test results in Table S2. Uncorrected traces: Fig. S7E,F.

### Face markings are enhanced after darkness, the stripe after light

A single recording cannot show how general these differences are. We therefore asked what state each marking is in after darkness and after 60 s of light across 29 fish and 477 such recordings, to test whether all markings are indeed faded after darkness and whether only the stripe, which dominates the default pattern of this species, is enhanced after light. To do so, we measured marking contrast in the first and last frame of each recording (Fig. 3B). The stripe and the bars were rarely fully pale (marking contrast below the paling floor; Methods), each in about 3% of recordings or fewer in both states. After darkness, however, they came close to it often: the marking contrast was within 5 units of the paling floor in 23% of stripe and 51% of bar recordings, and at the end of the light period still in 49% of bar but only 4% of stripe recordings. Between the two states the stripe moved away from the flank control in 26 of 29 fish (median change across fish +12.8 units; P < 0.001), whereas the bars showed no detectable change (−0.8 units; P = 0.37), although in between they enhanced and then faded again (Figs 3A, 4). The face markings started well above the flank control and ended close to it in all 29 fish (lachrymal stripe −9.3, iris −12.2 units; both *P* < 0.001; Wilcoxon signed-rank tests, Holm-corrected; Fig. 3B): their marking contrast was 5 units or less in 77% and 57% of recordings at the end of the light period, against 15% and 4% after darkness. The end state with enhanced stripes therefore matched our expectation of a return to the default pattern of the species, whereas the state after darkness did not match the expected general pale appearance because the face markings were enhanced.

### Face markings first fade, flank markings first enhance over a longer period

The two states show where each marking starts and ends, but not how it changes in between. We therefore asked which way each marking first changes when the light comes on. To do so, we took, per fish, the fraction of first change episodes that enhanced, where 0.5 indicates no bias (Fig. 3C; Methods). The response direction differed across the four markings (Friedman χ^2^ = 54.2, df = 3, n = 29 fish, P = 9.9 × 10^−12^; Fig. 3C; all test statistics in Table S2). Tested against the no-bias expectation of 0.5 (sign tests), both face markings faded (median share across fish: lachrymal stripe 0.33, P = 5.8 × 10^−5^; iris 0.17, P = 4.5 × 10^−7^) and both flank markings enhanced (stripe 0.72, P = 3.6 × 10^−4^; bars 0.70, P = 3.6 × 10^−4^). Pairwise comparisons (Wilcoxon signed-rank tests paired by fish, Holm-corrected) showed that every cross-region pair differed (all *P* ≤ 9.3 × 10^−5^). Within the flank the stripe and bars did not differ (W = 153.5, P = 0.81); within the face both faded, the iris somewhat more consistently than the lachrymal stripe (W = 59.5, P = 0.011), a difference whose size varied across the sensitivity checks (P = 0.0009–0.56; Table S2). Because sinking makes every marking read paler and can produce false fades, we repeated the test on the uncorrected traces, with all recordings and without those with early vertical movement (Fig. S7F; Table S2). With all recordings the face markings still faded and the stripe still enhanced (P = 0.038), but the enhancement of the bars was not significant (P = 0.052). Without the recordings in which the fish moved vertically early in the light period, all four markings had the same directions as on the corrected traces (all P ≤ 0.0025). Direction of color change is therefore organized by body region. From the first seconds of light the face markings fade while the flank markings enhance.

Direction shows that face and flank move apart, but not the timing of the change, which has two parts, when a marking starts to respond and how long it keeps changing. We first compared when the first change episode started. Across all four markings, onset did not differ significantly (Friedman χ^2^ = 7.1, df = 3, P = 0.068). Of the six pairs, the iris started before the bars (W = 59, P = 0.0062) and before the stripe (W = 85, P = 0.016; all other pairs P ≥ 0.55; tests as for direction). All markings typically began responding within about 2 s (Fig. S9; median across fish 0.8–1.5 s, depending on the marking). The iris started before the bars by 0.55 s (median across fish), and by 0.2–0.7 s in every sensitivity check. It started before the stripe by 0.45 s, but not with the slope thresholds at their lower end or on the uncorrected traces. No other pair differed in any check, and the test across all four markings ranged from P = 0.0060 to 0.33 (Table S2). Onset thus separates the regions only weakly, consistently only the iris from the bars.

Onset is only one part of the timing. The other is duration, how long a marking keeps changing before it reverses or levels off, which we compared for the first change episode across markings. Duration differed across markings (Friedman χ^2^ = 55.2, df = 3, P = 6.1 × 10^−12^; Fig. 3D). The flank markings lasted longer than the face markings, and every cross-region pair differed (all *P* ≤ 4.8 × 10^−7^). Within the flank the stripe and bars did not differ (W = 202, P = 0.75), nor did the lachrymal stripe and the iris within the face (W = 114.5, P = 0.15), except that the lachrymal stripe lasted longer when small first change episodes were left out (P = 0.023; Table S2). Median durations across fish were 4.0 s for the lachrymal stripe (interquartile range, IQR, 3.7–5.0 s), 3.8 s for the iris (3.4–4.4 s), 13.9 s for the bars (10.3–16.2 s) and 15.6 s for the stripe (7.0–16.7 s). Duration separates the two body regions, with the face markings responding over shorter periods. The regional split therefore appears in how long the markings change, but not, or only barely, in when they start.

### Marking responses consist of one to three directional phases

The first change episode describes only how a marking starts to change, but any change that follows could still be shared. We therefore asked whether the markings also differ in what follows. To do so, we segmented each marking’s average trajectory into directional phases and tested each phase at the fish level. The average stripe had one directional phase (rise), the bars two (rise, fall) and the iris and lachrymal stripe three (fall, rise, fall), and the first phase of each had the same direction as the first change episodes detected in single recordings (Fig. 3C). The iris and lachrymal stripe started and ended their phases at very similar times, while the rise of the average trajectory lasted longer in the stripe than in the bars (30.7 vs 18.5 s). In each phase, most recordings changed in the direction of the average, rather than a few strong responders producing it (Fig. 4A,B). Over time, recording-level direction agreement rose with the steepness of the average trajectory (Spearman ρ over frames 0.87–0.94, depending on the marking), peaking at 0.83–0.91 of recordings depending on the marking, and falling to chance at turning points and plateaus (Fig. 4A). Tested at the fish level, every phase was reproduced (Wilcoxon signed-rank tests against 0.5, Holm-corrected *P* ≤ 0.0012; Fig. 4B; also with the phases derived without the tested fish). The sensitivity checks found the same phases, including all three phases of the iris; without the first light period, the lachrymal stripe kept its early and late fall, but the rise between them was too weak to be found as a phase. In that window it still changed together with the iris, but no longer with the flank markings (Table S2). The face markings therefore pass through the same three phases, whereas the flank markings share their rise but not what follows.

**Figure 4.**
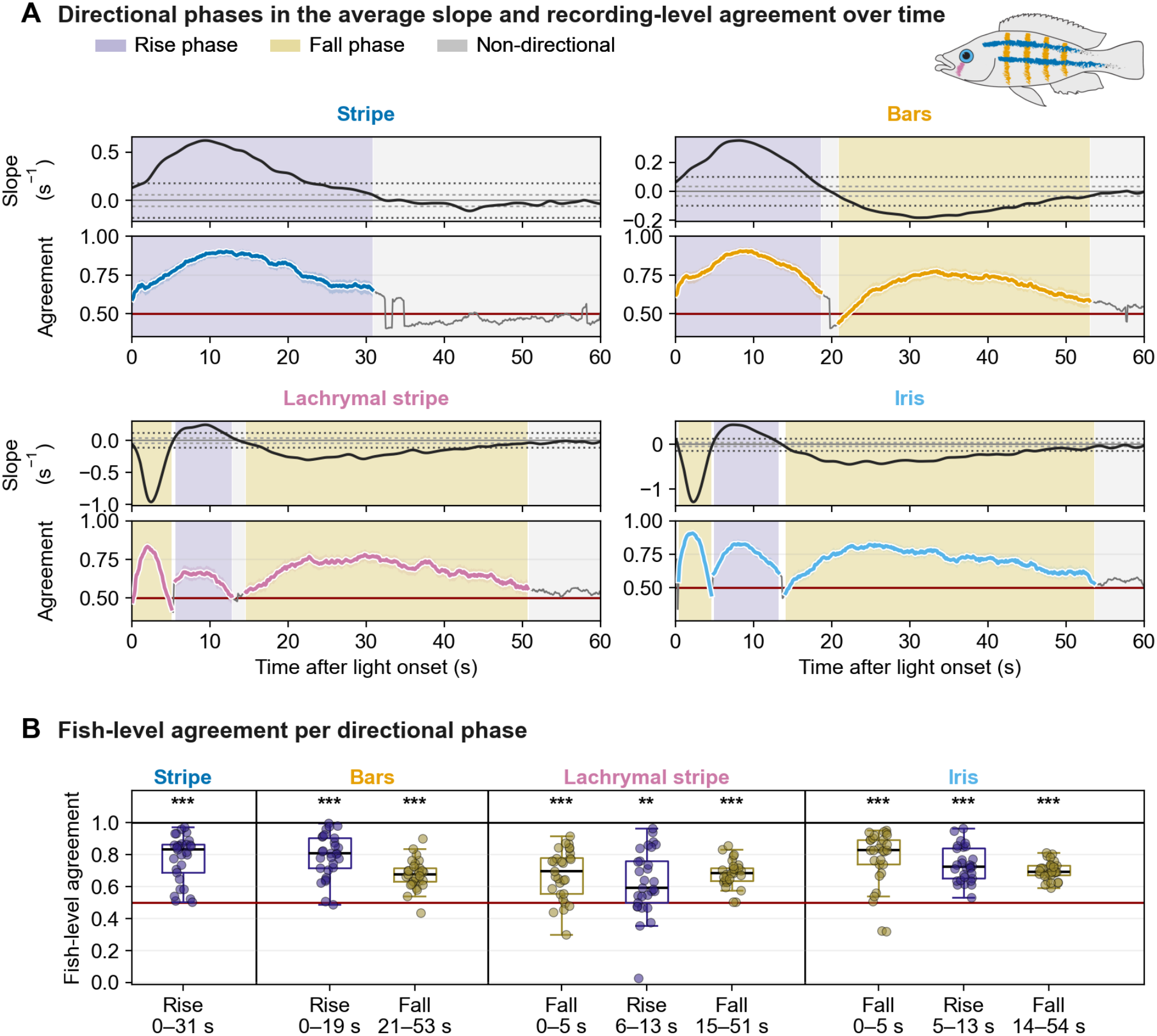
Directional phases of the average response per marking and how consistently recordings and fish follow them. (A) Average slope of the anchored marking intensity (Eqn 3) per marking over time, the directional phases derived from it, and the direction agreement over time: the share of recordings changing in the same direction as the average at each frame (shaded, 95% bootstrap CI over recordings; 477 recordings, 29 fish). Thin gray line, agreement outside the directional phases. Dotted and dashed lines, core and edge thresholds of the phases (Methods). Purple and yellow shading mark rise and fall phases, gray shading non-directional periods, and the dark red line in the agreement panels marks chance (0.5). (B) Fish-level agreement per directional phase (box plots as in Fig. 3): the share of a fish’s frames in which the marking changed in the direction of the phase, tested against chance (0.5) by Wilcoxon signed-rank tests (*n* = 29 fish; Holm-corrected across all nine phases). Significance levels as in Fig. 3.

### Markings couple and decouple across directional phases

Everything so far describes the markings one at a time. To test whether two markings change together or separately, we described their coupling (ρc; Methods) over time and tested it at the fish level within the directional phases. Over time, coupling (Fig. 5A; Fig. S10) stayed high within the face markings and varied in all other pairs. The flank markings were highly coupled during the early rise, decoupled from about 20 s, when the bars fell while the stripe enhanced further or plateaued, and coupled again weakly (ρc about 0.3, mean across fish) after about 40 s, when the stripe changed little and the bars kept fading slowly. The stripe coupled with the face markings only briefly during the early rise (about 5–14 s), whereas the bars coupled with them during the rise and again during the late fade of both. Tested at the fish level within directional phases (taken from the more structured marking; Fig. 5B), the two flank markings, and the two face markings, were coupled with each other in all their phases, but only the face markings at a high level throughout (median ρc across fish 0.62–0.73), while the flank markings were coupled at a high level during the bars’ rise (0.81) and much less during their fall (0.23). During the initial fall of the face markings, no face–flank pair was positively coupled, and the iris was negatively coupled with the bars (median ρc across fish −0.19, P = 0.0047; Figs 5, S10), as the iris faded while the bars enhanced, also in every sensitivity check; its negative coupling with the stripe (−0.31) was borderline (P = 0.053; 0.0024–0.053 across the sensitivity checks; Table S2). The between-region pairs then coupled during the face markings’ rise, but in the later fade only the bars stayed coupled with the face markings. Only the two face markings thus stayed strongly coupled for the whole response; the two flank markings were strongly coupled only at first, and the face–flank pairs only in some phases.

**Figure 5.**
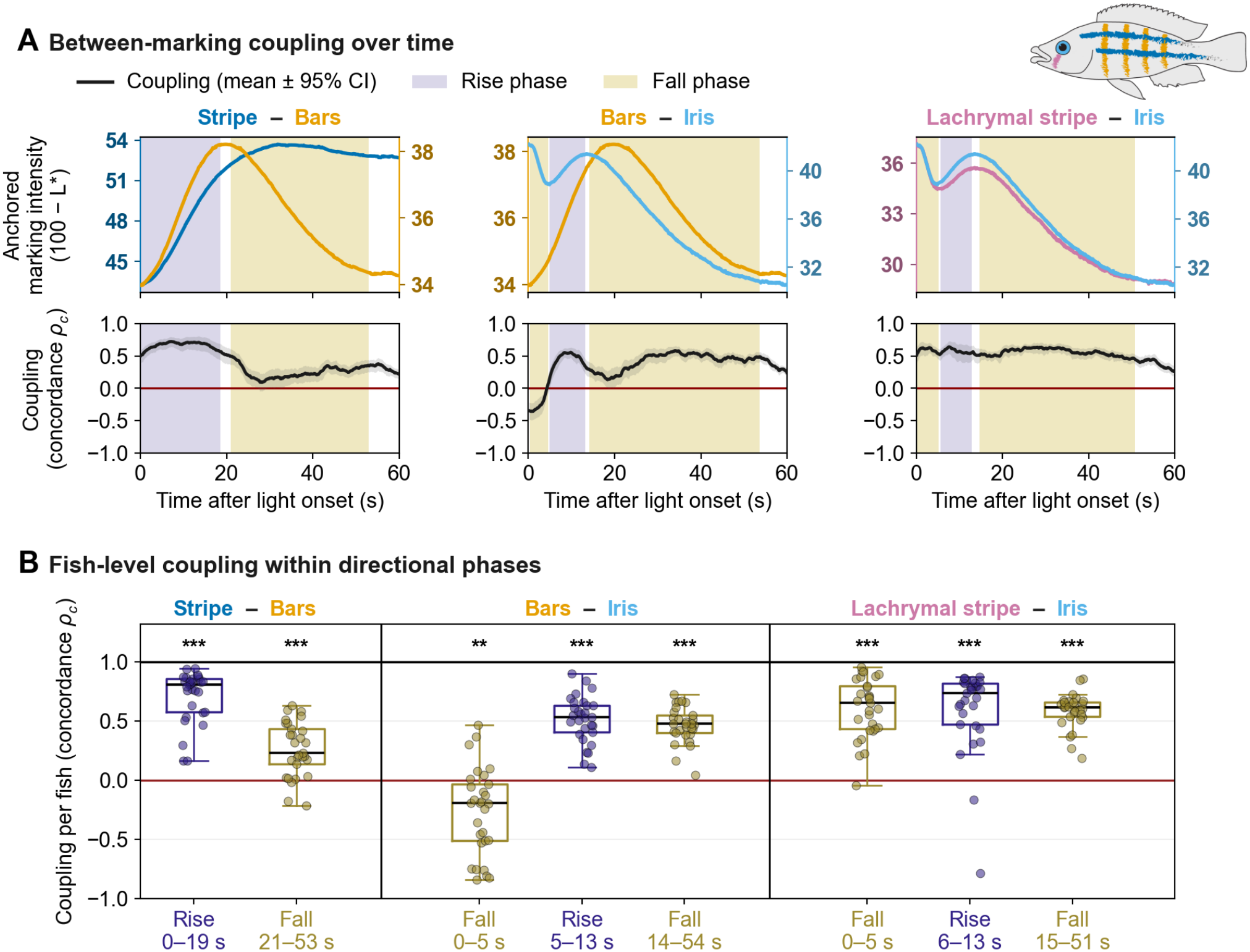
Between-marking coupling over time and within the directional phases of the average response. Coupling was measured using the concordance coefficient (ρc) (Lin, 1989), calculated per frame in a 5-s sliding window (Methods). (A) Average curves of the anchored marking intensity (Eqn 3; each marking on its own y-axis, colored by marking) and shaded directional phases, for illustration, and coupling over time per marking pair. One pair of each kind is shown: within the flank (stripe–bars), between flank and face (bars–iris) and within the face (lachrymal stripe–iris); the other three pairs are in Fig. S10. The dark red line marks zero coupling. Shaded, mean ± 95% bootstrap CI over fish. (B) Fish-level coupling per phase per marking pair (box plots as in Fig. 3). Each point is a fish’s median coupling within the phase window. Each phase was tested against 0 (no coupling) by two-sided Wilcoxon signed-rank tests (*n* = 29 fish, 477 recordings; Holm-corrected across all 17 pair × phase tests of Figs 5 and S10). Significance levels as in Fig. 3.

### Individual variation and a sex difference in the intraorbital stripe

Some fish departed from the typical response in one marking while responding typically in the others; three examples are shown in Fig. S11. One did not enhance its stripe (14 recordings; Fig. S11A) and one kept its bars enhanced like the stripe instead of fading them (17 recordings; Fig. S11B). The mean trajectories of these two markings did not follow those of the other fish (Pearson *r* with the mean trajectory of the other fish: −0.08 and 0.09, against a median of 0.95 and 0.87 over all fish), whereas the other markings of the two fish did (r = 0.88–0.98). In the third example the lachrymal stripe showed only a fade instead of the triphasic response (17 recordings; Fig. S11C) while the iris responded typically. Within the iris, the intraorbital stripe was darker than the rest of the iris in males but not in females (median across fish +5.2 vs −0.9 units; 17 males, 9 females; Mann–Whitney U test, P = 2.0 × 10^−4^; Fig. S5D). In five of the nine females the intraorbital stripe was the paler part (per-fish median difference 0.9–8.7 units, lowest and highest of these fish; paler in 94–100% of their recordings), and in no male.

## DISCUSSION

The melanic markings of a cichlid did not respond to light after darkness as one coordinated pattern, nor as four independent traits, but by body region at first, with only the face markings staying coordinated throughout. The light stimulus elicited color change reliably and the traces produced by our method matched what can be seen in the recordings (Fig. 2; Movie 1) and made visible what is hard to track or judge visually, such as brief and small changes, the timing of transitions and how change aligns or diverges between markings.

### Face and flank markings respond as separate units initially

Early in the response, direction, duration and coupling split the markings by body region. Every face–flank pair differed in the direction and duration of the first change, whereas the two markings within a region did not or only slightly (Fig. 3), the face markings fading briefly while the flank markings enhanced for longer. During this initial fade, the face markings showed no positive coupling with the flank markings (Figs 5, S10). For the face the unity persisted, its two markings staying strongly coupled throughout whereas the flank markings diverged later, as the bars joined the face markings in fading (Fig. 5). Notably, the two face markings changed together although they belong to different organs, the eye and the skin.

All markings typically began to change within about 2 s of light onset (Fig. S9). Hormonal color change is generally slower than neural change (Chang and Caves, 2025; Neill, 1940), so neural control presumably carries the first seconds of the response. Regional neural control has a precedent in cichlids, the lachrymal stripe of *A. burtoni* being supplied by its own branch of the maxillary nerve, whose stimulation aggregates the pigment and whose lesion disperses it at once (Muske and Fernald, 1987a). Because face and flank changed at the same time in opposite directions, a single body-wide signal cannot account for the response: either the two regions receive different signals, or their chromatophores respond oppositely to the same one. Which applies in *H. sauvagei* remains to be investigated.

### Face and flank are held in opposite states in darkness

Fishes are generally expected to pale in darkness, although some species settle in intermediate states or show enhanced markings (see Introduction). For cichlids the few reports point both ways. Some contradict paling, as the angelfish *Pterophyllum* darkens in complete darkness (Tomita, 1938), *Aequidens tetramerus* switches between many patterns at night (Beebe, 1943), and when the light was switched on in the early morning both bars and stripes were enhanced in *Astatotilapia flaviijosephi* (Werner, 1976). In contrast, dominant *A. burtoni* males lack their dominance coloration, which includes an enhanced lachrymal stripe (Muske and Fernald, 1987a), when the lights come on in the morning and regain it within minutes (Burmeister et al., 2005). Our fish matched the expectation of paling in darkness only on the flank, and only partly. After two minutes of darkness the stripe was paler than at the end of the light period and the bars about as pale, both rarely fully pale (based on our paling floor criterion), whereas the iris and lachrymal stripe were enhanced. We found no report of a fish holding its face and flank melanic markings in opposite states after such a short exposure to darkness. Opposite states in different body regions are known at night in other fishes including the needlefish *Strongylura notata*, which on dark moonless nights turns pale on the back but almost black on the belly (Breder, 1949). After two minutes of darkness the flank markings were close to the paling floor in many recordings and at it in a few, the bars no more often than after light. In other species paling has been reported to be quick at first and then continue slowly for hours (Wykes, 1937), so longer darkness might bring more recordings to the floor. It would be worth examining how iridophores are arranged in the markings of our fish and whether they contribute to fading through a change of their own as they likely do in *A. burtoni* (Muske and Fernald, 1987b).

### Hormones could produce region-specific regulation

Holding the face and the flank in opposite states requires something that acts differently on the two regions, and hormones are a plausible candidate. Adrenaline injection aggregates the iris melanophores more reliably than those of the skin (Breder and Rasquin, 1950; Rasquin, 1958), and in isolated tissue of the sand goby, adrenocorticotropic hormone acted most strongly on the melanophores of the eye (Nilsson Sköld et al., 2015). Melatonin, which is linked to night-time coloration, acts oppositely on melanophores in different parts of the skin of the pencilfish *Nannostomus beckfordi* (Nishi and Fujii, 1992), and in the damselfish *Chromis viridis* it produced a pattern like the night coloration, with enhanced flank stripes and a dark ring around the eye (Sparwasser, 1987).

Hormonal control is generally slower than neural control (Chang and Caves, 2025; Neill, 1940), but two minutes of darkness may be long enough. In the butterflyfish *Chaetodon melannotus* the back darkens within a minute of the light being switched off, which Fricke (1973) attributed to hormones. Our two minutes of darkness thus leave a hormone ample time to act, whereas onsets typically within about 2 s of light leave none. The state after darkness could therefore be set by hormones as well as by nerves, while the first response to light presumably relies on nerves. Varying the duration and level of darkness would be a possible manipulation to separate the two.

### Region-specific responses may serve concealment

Our fish did not adopt a general concealment pattern in which all markings are enhanced (Myrberg, 1965), but instead displayed enhanced face markings (iris, lachrymal stripe) and faded flank markings (bars, stripe). At first, this state seems unlikely to reduce detectability, as it increases internal contrast both within the face and between face and flank. Considered region by region, however, it may still be adaptive. The pupil of our fish is very dark, so when the iris is faded, the eye becomes a particularly salient feature, high in contrast and circular. As light dims, the contrast thresholds of visual predators rise (Johnsen, 2014) and their detection distances for prey shrink (Mazur and Beauchamp, 2003; Michels et al., 2025), so high-contrast features might be what gives prey away at close range. Enhancing the iris and lachrymal stripe could conceal the pupil. The flank, on the other hand, has no fixed dark features, so fading reduces its internal contrast. The combined state could therefore reflect the best option for each region rather than a single body-wide strategy, provided the fish also show it at the light levels at which they face visually hunting predators. A major predator of Lake Victoria haplochromines, the Nile perch *Lates niloticus*, possesses a tapetum lucidum (van Zwieten et al., 2016), which enhances vision in dim light, and also feeds at night (Goudswaard et al., 2004; Olowo et al., 2004).

### Face markings respond in three phases

On average, our face markings responded in three phases, each reproduced at the fish level. To our knowledge no comparable three-phase sequence has been described in a fish, though few studies have followed a single marking at a resolution that would reveal one. The second and third, a rise and fall, may correspond to the transient darkening known from other species and to the transient enhancement of the bars. Killifish *Fundulus heteroclitus* kept in darkness were pale and, when placed on a white background in light, darkened within seconds, stayed dark for about 5 min and then paled again to match the background (Parker and Lanchner, 1922). In the clingfish *Lepadogaster gouani* (Wykes, 1937), as in the dwarf chameleon *Lophosaura pumila* (Zoond and Eyre, 1934), melanophores expanded within the first minute of light and contracted again within 15–20 min. These studies describe a transient of the whole body (killifish) or of one skin region (clingfish and chameleon). In our fish it appears in all the markings whose final state is faded (bars, iris, lachrymal stripe) but not in the stripe. Furthermore, in all three species the transient started from the pale state reached in darkness, whereas our face markings were enhanced after darkness and first faded briefly before enhancing and fading again, roughly when the bars did in the average trajectories (Figs 3A, 4). The bars, which lack the initial fade, are thus a more direct equivalent.

Nor did we find a report of a fade preceding such a transient. Markings enhanced in darkness have been reported to fade in light (Breder, 1949; Gibson, 1968), but without further phases. The initial fade, setting in within the first seconds and lasting about 4 s, resembles a startle response both in its context, the light having just switched on, and in its quick onset and short course. Rapid color change in response to disturbance is said to occur in many fishes (Chang and Caves, 2025). For example, in the spadefish *Chaetodipterus faber*, minor frights briefly pale the light bands, described as nervous ‘starts’, and taps on the tank can lighten or darken them (Breder and Rasquin, 1955). The triphasic face response may thus combine a fast initial fade, possibly a startle response, with the transient enhancement also seen in the bars and reported in other species.

### Light acting through different routes could shape response phases

Light could reach the pigment cells through the eyes, the pineal region, photoreceptors in the skin, or the melanophores themselves. A local response of the skin to light has rarely been seen in live fish (Jordan, 1917; von Frisch, 1912), and direct responses of melanophores are known mainly from isolated or cultured skin (Chen et al., 2013; Smith, 1939). The eyes mediate background adaptation, darkening or paling the fish depending on whether the lower or the upper retina is lit more (Gentle, 1972), whereas the pineal region also responds to light (von Frisch, 1911) but, lit from above, is unlikely to report the background. Two responses are accordingly distinguished (Hogben and Landgrebe, 1940; Waring, 1942): a non-visual one, in which fish are dark in light and pale in darkness even without eyes, and a visual one, in which the eyes set the shade to the background and usually overrule the first. Together they could explain the transient darkening. Blinded minnows, clingfish and killifish darken in light and stay dark (Parker et al., 1935; von Frisch, 1911; Wykes, 1937), whereas sighted fish on a white background darken and then pale again within minutes (Parker and Lanchner, 1922; Wykes, 1937). The non-visual darkening is thus countered by the paling that the eyes command, and on a black background it persists, as in blinded fish irrespective of background (Parker et al., 1935; Wykes, 1937). Non-visual control can thus temporarily prevail over the eyes, although why and how the two are integrated is unclear (Duarte et al., 2025). In the minnow the non-visual response seems to be sensed mainly, but not only, in the pineal region, and it survives destruction of the pineal there and in a catfish (von Frisch, 1911; Wykes, 1938). In our fish, this account can explain the rise and fall of the bars, iris and lachrymal stripe. The stripe may have stayed enhanced because its non-visual rise already matches the state the eyes set for the bright background. Opaque eye caps (Pitcher et al., 1976) or a reversible block of the optic nerves (Edwards and Grafstein, 1983) would show whether only the fall or also the rise depends on the eyes, a dark background whether the fall of most markings is background adaptation, and, with vision removed, shading the head or the body would separate the pineal from the skin route (von Frisch, 1911).

### Individual fish differ in single-marking responses

Measuring the markings separately also revealed fish that departed from the typical response in a single marking (three examples in Fig. S11). Within the iris, the intraorbital stripe also differed between the sexes, being darker than the rest of the iris in males but not in females, in about half of which the rest of the iris was the darker part, most strongly in one female (Fig. S5). In other haplochromines the lachrymal stripe is displayed mainly by territorial males, and by females around spawning and brood care (Fernald and Hirata, 1979; Heller, 1981; Werner, 1976), and the sex difference in the intraorbital stripe may reflect this. It would be interesting to understand why the stripe is the darker part in males and the paler part in some females, and how melanophore density, iridophores and hormones contribute. Consistent individual differences in the response to light after darkness have been described in minnows, which either paled or darkened in light after a few minutes of darkness, and some kept their way of responding over 3 weeks (von Frisch, 1911). Such differences could help localize and elucidate control rather than obscure it. In *A. burtoni*, such a difference lies in the pigment cells rather than the nerves. Territorial males that never display the lachrymal stripe have melanophores and iridophores in that region that hold less pigment, with the melanin permanently aggregated, while their nerve supply is indistinguishable from that of males that display it (Muske and Fernald, 1987a; Muske and Fernald, 1987b). Similar approaches could show whether atypical responses like ours arise in the pigment cells or in their control, and whether they constitute discrete morphs, which could be especially informative (Duarte et al., 2017).

### Conclusion and outlook

In fish, quantified time courses of color change remain scarce (Chang and Caves, 2025; Sand, 1935), and the few that exist measured the whole body or one or two regions, mostly by hand (Burns et al., 2024; John et al., 2023; Tosetto et al., 2023). Here, measuring a haplochromine cichlid marking by marking and continuously, we found the response to light after darkness to be far more structured than expected, differing in direction, timing and phase structure between body regions (face and flank) and between individuals. What distinguishes the face from the flank, how far this regional organization extends across the body, and whether cichlids share it, remain to be uncovered.

Rapid color change offers a window into the control of pigment cells, its behavioral and ecological functions, and internal processes and states, such as perception in camouflaging cuttlefish (Woo et al., 2023), motivational state in cichlids (Baerends et al., 1986) and active sleep in octopus (Pophale et al., 2023). The methods developed for this study could help elucidate how and why fish change color, particularly when combined with established paradigms such as background adaptation, light manipulations or pharmacological treatments. If optimized for free-swimming fish, they could also be combined with behavioral analysis in larger aquaria, in social contexts and across species, to focus on the situations where color change is thought to matter most, such as predator avoidance, territoriality or courtship.

## LIST OF SYMBOLS AND ABBREVIATIONS

A: anchored marking intensity (Eqn 3)
C: marking contrast (Eqn 2)
CI: confidence interval
L*: CIE 1976 lightness (0, black; 100, white); marking intensity is expressed as 100 − L*
I: marking intensity (100 − L*; Eqn 1)
IQR: interquartile range
ROI: region of interest
*ρ*_c_: windowed concordance coefficient (adapted from Lin’s concordance correlation coefficient)

## ACKNOWLEDGEMENTS

For feedback regarding designing and running the computer vision pipeline we want to thank Hannah Weller and Dimitri Meistermann. For feedback and inspiration during the conceptualization of the experimental setup we want to thank Ammon Perkes and Kate Laskowski. The authors wish to acknowledge CSC – IT Center for Science, Finland, for computational resources.

## AUTHOR CONTRIBUTIONS

Conceptualization: J.H., C.F.K.; Methodology: J.H., C.F.K.; Software: J.H.; Validation: J.H.; Formal analysis: J.H., C.F.K.; Investigation: J.H.; Resources: C.F.K.; Data curation: J.H.; Writing - original draft: J.H., C.F.K.; Writing - review & editing: J.H., C.F.K.; Visualization: J.H., C.F.K.; Supervision: C.F.K.; Project administration: C.F.K.; Funding acquisition: C.F.K.

## DATA AND RESOURCE AVAILABILITY

The processed data, the trained keypoint detection networks and the exemplary recording are archived on Zenodo (https://doi.org/10.5281/zenodo.25053524), and all code needed to reproduce the results at https://doi.org/10.5281/zenodo.25052919 under the MIT license; the code is also available on GitHub (https://github.com/JanHaege/fish-melanic-marking-quantification). The raw video recordings are available through the Fairdata IDA service (https://doi.org/10.23729/fd-886b703f-330a-3df3-9a0e-a4076db33619); the list of these files with their checksums is part of the data record.

## REFERENCES

Baerends, G. P. and Baerends-van Roon, J. M. (1950). An Introduction to the Study of the Ethology of the Cichlid Fishes. Behaviour. Supplement III– 243.

Baerends, G. P., Wanders, J. B. W. and Vodegel, R. (1986). The relationship between marking patterns and motivational state in the pre-spawning behaviour of the cichlid fish Chromidotilapia guentheri (Sauvage). Netherlands Journal of Zoology 36, 88–116.

Baldaccini, N. E. (1973). An ethological study of reproductive behaviour including the colour patterns of the cichlid fish Tilapia mariae (Boulenger). Monitore Zoologico Italiano Italian Journal of Zoology 7, 247–290.

Barel, C. D. N., Van Oijen, M. J. P., Witte, F. and Witte-Maas, E. L. M. (1977). An introduction to the taxonomy and morphology of the haplochromine Cichlidae from Lake Victoria. A manual to Greenwood’s revision papers. Netherlands Journal of Zoology 27, 333–389.

Barlow, G. W. (1974). Contrasts in Social Behavior between Central American Cichlid Fishes and Coral-reef Surgeon Fishes. Am. Zool. 14, 9–34.

Baylis, J. R. (1974). The Behavior and Ecology of Herotilapia multispinosa (Teleostei, Cichlidae). Z. Tierpsychol. 34, 115–146.

Beebe, W. (1943). Pattern and color in the cichlid fish, Aequidens tetramerus. Zool. Sci. Contrib. N. Y. Zool. Soc. 28, 13–16.

Bouguet, J.-Y. (2000). Pyramidal Implementation of the Affine Lucas Kanade Feature Tracker: Description of the Algorithm. Santa Clara, CA: Intel Corporation, Microprocessor Research Labs.

Bradski, G. (2000). The OpenCV Library. Dr. Dobb’s Journal of Software Tools.

Breder, C. M. (1949). On the relationship of social behavior to pigmentation in tropical shore fishes. Bull. Am. Mus. Nat. Hist. 94, 83–106.

Breder, C. M. and Rasquin, P. (1950). A Preliminary Report on the Role of the Pineal Organ in the Control of Pigment Cells and Light Reactions in Recent Teleost Fishes. Science (1979). 111, 10–12.

Breder, C. M. and Rasquin, P. (1955). Further notes on the pigmentary behavior of Chaetodipterus in reference to background and water transparency. Zool. Sci. Contrib. N. Y. Zool. Soc. 40, 85–90.

Brown, F. A. (1936). Light intensity and melanophore response in the minnow, Ericymba buccata Cope. Biol. Bull. 70, 8–15.

Bui, S., Oppedal, F., Korsøen, Ø. J., Sonny, D. and Dempster, T. (2013). Group Behavioural Responses of Atlantic Salmon (Salmo salar L.) to Light, Infrasound and Sound Stimuli. PLoS One 8, e63696–.

Burmeister, S. S., Jarvis, E. D. and Fernald, R. D. (2005). Rapid Behavioral and Genomic Responses to Social Opportunity. PLoS Biol. 3, e363.

Burns, A. L., Licht, M., Heathcote, R. J. P., Krause, J. and Hansen, M. J. (2024). Rapid color change in a group-hunting pelagic predator attacking schooling prey. Current Biology 34, R131–R132.

Burton, D., Borgaonkar, J. and Everard, B. A. (1991). Evidence for spontaneous neuro-melanophore activity in Pseudopleuronectes americanus (Teleostei; Pleuronectiformes) during total darkness. Experientia 47, 40–42.

Chang, D. G. and Caves, E. M. (2025). The behavioral ecology of rapid color change in fishes: Context, diversity, & open questions. In Advances in the Study of Behavior, pp. 119–178. Academic Press.

Chen, S.-C., Robertson, R. M. and Hawryshyn, C. W. (2013). Possible Involvement of Cone Opsins in Distinct Photoresponses of Intrinsically Photosensitive Dermal Chromatophores in Tilapia Oreochromis niloticus. PLoS One 8, e70342.

Coeckelberghs, V. (1976). Contribution to the ethology of Limnotilapia Dardennei (Boulenger, 1899)(Pisces, Cichlidae) I. Description of the elementary actions and the patterns of markings. Behavioural Processes 1, 105–124.

Danielson, R. N. (1938). Light Intensity and Melanophore Response in a Cyprinid Fish. Physiol. Zool. 11, 292–298.

Duarte, R. C., Flores, A. A. V and Stevens, M. (2017). Camouflage through colour change: mechanisms, adaptive value and ecological significance. Philos. Trans. R. Soc. Lond. B Biol. Sci. 372, 20160342.

Duarte, R. C., Wade, N. M. and Stevens, M. (2025). Animal colour change: proximate mechanisms, evolutionary ecology and response to anthropogenic impacts. Journal of Experimental Biology 228, jeb249764.

Edwards, D. L. and Grafstein, B. (1983). Intraocular tetrodotoxin in goldfish hinders optic nerve regeneration. Brain Res. 269, 1–14.

Falter, U. (1987). Description des patrons de coloration chez Oreochromis niloticus (L.) (Teleostei: Cichlidae). Annales de la Société Royale Zoologique de Belgique 117, 201–219.

Fernald, R. D. (1977). Quantitative behavioural observations of Haplochromis burtoni under semi-natural conditions. Anim. Behav. 25, 643–653.

Fernald, R. D. and Hirata, N. R. (1979). The Ontogeny of Social Behavior and Body Coloration in the African Cichlid Fish Haplochromis burtoni. Z. Tierpsychol. 50, 180–187.

Fricke, H. W. (1973). Der Einfluß des Lichtes auf Körperfärbung und Dämmerungsverhalten des Korallenfisches Chaetodon melanotus. Mar. Biol. 22, 251–262.

Fryer, G. and Iles, T. D. (1972). The cichlid fishes of the great lakes of Africa : their biology and evolution. Edinburgh: Oliver and Boyd.

Fujii, R. (2000). The regulation of motile activity in fish chromatophores. Pigment Cell Res. 13, 300–319.

Garrido-Jurado, S., Muñoz-Salinas, R., Madrid-Cuevas, F. J. and MarínJiménez, M. J. (2014). Automatic generation and detection of highly reliable fiducial markers under occlusion. Pattern Recognit. 47, 2280–2292.

Gentle, M. J. (1972). The eye and colour change in the minnow (Phoxinus phoxinus L.). Journal of Experimental Biology 57, 701–707.

Gerwin, J., Urban, S., Meyer, A. and Kratochwil, C. F. (2021). Of bars and stripes: A Malawi cichlid hybrid cross provides insights into genetic modularity and evolution of modifier loci underlying colour pattern diversification. Mol. Ecol. 30, 4789–4803.

Gibson, R. N. (1968). The Agonistic Behaviour of Juvenile Blennius Pholis L. (Teleostei). Behaviour 30, 192–217.

Goudswaard, K., Wanink, J. H., Witte, F., Katunzi, E. F. B., Berger, M. R. and Postma, D. J. (2004). Diel vertical migration of major fish-species in Lake Victoria, East Africa. Hydrobiologia 513, 141–152.

Gower, J. C. (1975). Generalized Procrustes Analysis. Psychometrika 40, 33–51.

Heiligenberg, W., Kramer, U. and Schulz, V. (1972). The angular orientation of the black eye-bar in Haplochromis burtoni (Cichlidae, Pisces) and its relevance to aggressivity. Z. Vgl. Physiol. 76, 168–176.

Heller, J. (1981). Aggression colour pattern of Astatotilapia flaviijosephi (Teleostei: Cichlidae) in the aquarium. Isr. J. Zool. 30, 88–91.

Hendrick, L. A., Carter, G. A., Hilbrands, E. H., Heubel, B. P., Schilling, T. F. and Le Pabic, P. (2019). Bar, stripe and spot development in sanddwelling cichlids from Lake Malawi. Evodevo 10, 18.

Hogan, B. G., Cuthill, I. C. and Scott-Samuel, N. E. (2016). Dazzle camouflage, target tracking, and the confusion effect. Behavioral Ecology 27, 1547–1551.

Hogben, L. and Landgrebe, F. (1940). The pigmentary effector system -IX. The receptor fields of the teleostean visual response. Proc. R. Soc. Lond. B Biol. Sci. 128, 317–342.

Holm, S. (1979). A Simple Sequentially Rejective Multiple Test Procedure. Scandinavian Journal of Statistics 6, 65–70.

Hulscher-Emeis, T. M. (1992). The variable colour patterns of Tilapia zillii (Cichlidae): integrating ethology, chromatophore regulation and the physiology of stress. Netherlands Journal of Zoology 42, 525–560.

Hurd, P. L. (1997). Cooperative signalling between opponents in fish fights. Anim. Behav. 54, 1309–1315.

John, L., Santon, M. and Michiels, N. K. (2023). Scorpionfish rapidly change colour in response to their background. Front. Zool. 20, 10.

Johnsen, S. (2014). Hide and Seek in the Open Sea: Pelagic Camouflage and Visual Countermeasures. Ann. Rev. Mar. Sci. 6, 369–392.

Jordan, H. (1917). INTEGUMENTARY PHOTOSENSITIVITY IN A MARINE FISH, EPINEPHELUS STRIATUS BLOCH. American Journal of PhysiologyLegacy Content 44, 259–274.

Kalman, R. E. (1960). A New Approach to Linear Filtering and Prediction Problems. Journal of Basic Engineering 82, 35–45.

Khokhar, R. (1971). The chromatic physiology of the catfish Ictalurus melas (Rafinesque)—I. The melanophore responses of intact and eyeless fish. Comp. Biochem. Physiol. A Physiol. 39, 531–543.

Kratochwil, C. F., Liang, Y., Gerwin, J., Woltering, J. J. M., Urban, S., Henning, F., Machado-Schiaffino, G., Hulsey, C. D. and Meyer, A. (2018). Agouti-related peptide 2 facilitates convergent evolution of stripe patterns across cichlid fish radiations. Science (1979). 362, 457–460.

Kratochwil, C. F., Liang, Y., Gerwin, J., Franchini, P. and Meyer, A. (2022). Comparative ontogenetic and transcriptomic analyses shed light on color pattern divergence in cichlid fishes. Evol. Dev. 24, 158–170.

Kratochwil, C. F., Kuwalekar, M., Haege, J. and Karagic, N. (2023). Building and Managing a Tropical Fish Facility: A Do-It-Yourself Guide. ArXiv doi:10.48550/arXiv.2309.00389.

Kröger, R. H. H., Campbell, M. C. W., Fernald, R. D. and Wagner, H.-J. (1999). Multifocal lenses compensate for chromatic defocus in vertebrate eyes. Journal of Comparative Physiology A 184, 361–369.

Leong, C.-Y. (1969). The quantitative effect of releasers on the attack readiness of the fish Haplochromis burtoni (Cichlidae, Pisces). Z. Vgl. Physiol. 65, 29–50.

Lin, L. I.-K. (1989). A Concordance Correlation Coefficient to Evaluate Reproducibility. Biometrics 45, 255–268.

Lucas, B. D. and Kanade, T. (1981). An Iterative Image Registration Technique with an Application to Stereo Vision. In Proceedings of the Seventh International Joint Conference on Artificial Intelligence (IJCAI-81), pp. 674–678. International Joint Conferences on Artificial Intelligence.

Markert, J. A. and Arnegard, M. E. (2007). Size-dependent use of territorial space by a rock-dwelling cichlid fish. Oecologia 154, 611–621.

Mathis, A., Mamidanna, P., Cury, K. M., Abe, T., Murthy, V. N., Mathis, M. W. and Bethge, M. (2018). DeepLabCut: markerless pose estimation of user-defined body parts with deep learning. Nat. Neurosci. 21, 1281–1289.

Mazur, M. M. and Beauchamp, D. A. (2003). A comparison of Visual Prey Detection Among Species of Piscivorous Salmonids: Effects of Light and Low Turbidities. Environ. Biol. Fishes 67, 397–405.

Michels, N. O., Smith, Q. C., Rogers, L. S., Hrabik, T. R., Sass, G. G. and Mensinger, A. F. (2025). Visual sensitivity, foraging behavior, and success of walleye (Sander vitreus) under ecologically relevant downwelling light conditions. Environ. Biol. Fishes 108, 147–160.

Muske, L. E. and Fernald, R. D. (1987a). Control of a teleost social signal. I. Neural basis for differential expression of a color pattern. J. Comp. Physiol. A 160, 89–97.

Muske, L. E. and Fernald, R. D. (1987b). Control of a teleost social signal. II. Anatomical and physiological specializations of chromatophores. J. Comp. Physiol. A 160, 99–107.

Myrberg, A. A. (1965). A descriptive analysis of the behaviour of the african cichlid fish, Pelmatochromis guentheri (Sauvage). Anim. Behav. 13, 312–329.

Neil, S. J. (1984). Color Pattern Variability and Behavioral Correlates in the Firemouth Cichlid, Cichlasoma meeki. Copeia 1984, 534–538.

Neill, R. M. (1940). On the existence of two types of chromatic behaviour in teleostean fishes. Journal of Experimental Biology 17, 74–95.

Nilsson Sköld, H., Aspengren, S. and Wallin, M. (2013). Rapid color change in fish and amphibians function, regulation, and emerging applications. Pigment Cell Melanoma Res. 26, 29–38.

Nilsson Sköld, H., Yngsell, D., Mubashishir, M. and Wallin, M. (2015). Hormonal regulation of colour change in eyes of a cryptic fish. Biol. Open 4, 206–211.

Nishi, H. and Fujii, R. (1992). Novel receptors for melatonin that mediate pigment dispersion are present in some melanophores of the pencil fish (Nannostomus). Comparative Biochemistry and Physiology Part C: Comparative Pharmacology 103, 263–268.

Olowo, J. P., Chapman, L. J., Chapman, C. A. and Ogutu-Ohwayo, R. (2004). The distribution and feeding ecology of the characid Brycinus sadleri in Lake Nabugabo, Uganda: implications for persistence with Nile perch (Lates niloticus). Afr. J. Aquat. Sci. 29, 13–23.

Parker, G. H. and Lanchner, A. J. (1922). The responses of Fundulus to white, black and darkness. American Journal of Physiology-Legacy Content 61, 548–550.

Parker, G. H., Brown, F. A. and Odiorne, J. M. (1935). The Relation of the Eyes to Chromatophoral Activities. Proceedings of the American Academy of Arts and Sciences 69, 439–462.

Pitcher, T. J., Partridge, B. L. and Wardle, C. S. (1976). A Blind Fish Can School. Science (1979). 194, 963–965.

Pophale, A., Shimizu, K., Mano, T., Iglesias, T. L., Martin, K., Hiroi, M., Asada, K., Andaluz, P. G., Van Dinh, T. T., Meshulam, L., et al. (2023). Wake-like skin patterning and neural activity during octopus sleep. Nature 619, 129–134.

Ramachandran, V. S., Tyler, C. W., Gregory, R. L., Rogers-Ramachandran, D., Duensing, S., Pillsbury, C. and Ramachandran, C. (1996). Rapid adaptive camouflage in tropical flounders. Nature 379, 815–818.

Rasquin, P. (1958). Studies in the control of pigment cells and light reactions in Recent teleost fishes. Part 1, Morphology of the pineal region, Part 2, Reactions of the pigmentary system to hormonal stimulation. Bull. Am. Mus. Nat. Hist. 115, 1–68.

Rauch, H. E., Tung, F. and Striebel, C. T. (1965). Maximum likelihood estimates of linear dynamic systems. AIAA Journal 3, 1445–1450.

Reebs, S. G. (2002). Plasticity of diel and circadian activity rhythms in fishes. Rev. Fish Biol. Fish 12, 349–371.

Sand, A. (1935). The comparative physiology of colour response in reptiles and fishes. Biological Reviews 10, 361–382.

Satopaa, V., Albrecht, J., Irwin, D. and Raghavan, B. (2011). Finding a “Kneedle” in a Haystack: Detecting Knee Points in System Behavior. In 2011 31st International Conference on Distributed Computing Systems Workshops, pp. 166–171.

Seabold, S. and Perktold, J. (2010). Statsmodels: Econometric and Statistical Modeling with Python. In Proceedings of the 9th Python in Science Conference, pp. 92–96.

Seehausen, O. and Bouton, N. (1998). The community of rock-dwelling cichlids in Lake Victoria. Bonner zoologische Beiträge 47, 301–311.

Seehausen, O., Mayhew, P. J. and Van Alphen, J. J. M. (1999). Evolution of colour patterns in East African cichlid fish. J. Evol. Biol. 12, 514–534.

Smith, D. C. (1939). The Responses of Melanophores in Isolated Fish Scales. Am. Nat. 73, 235–246.

Sparwasser, K. (1987). The Influence of Metoclopramide and Melatonin on Activity and Schooling Behaviour in Chromis viridis (CUVIER, 1830; Pomacentridae, Teleostei). Marine Ecology 8, 297–312.

Sugimoto, M. (2002). Morphological color changes in fish: regulation of pigment cell density and morphology. Microsc. Res. Tech. 58, 496–503.

Tomita, G. (1938). The Physiology of Color Changes in Fishes I. The Use of the Angelfish as a Test Material. Journal of the Shanghai Science Institute, Section IV 4, 1–8.

Tosetto, L., Hart, N. S. and Williamson, J. E. (2023). Dynamic colour change as a signalling tool in bluelined goatfish (Upeneicthtys lineatus). Ecol. Evol. 13, e10328.

van Zwieten, P. A. M., Kolding, J., Plank, M. J., Hecky, R. E., Bridgeman, T. B., MacIntyre, S., Seehausen, O. and Silsbe, G. M. (2016). The Nile perch invasion in Lake Victoria: cause or consequence of the haplochromine decline? Canadian Journal of Fisheries and Aquatic Sciences 73, 622–643.

Virtanen, P., Gommers, R., Oliphant, T. E., Haberland, M., Reddy, T., Cournapeau, D., Burovski, E., Peterson, P., Weckesser, W., Bright, J., et al. (2020). SciPy 1.0: fundamental algorithms for scientific computing in Python. Nat. Methods 17, 261–272.

von Frisch, K. (1911). Beiträge zur Physiologie der Pigmentzellen in der Fischhaut. Pflugers Arch. Gesamte Physiol. Menschen Tiere 138, 319–387.

von Frisch, K. (1912). Über farbige Anpassung bei Fischen. Zoologische Jahrbücher. Abteilung für allgemeine Zoologie und Physiologie der Tiere 32, 171–230.

Voss, J. (1980). Color patterns of African cichlids. T.F.H. Publications. Waring, H. (1942). THE CO-ORDINATION OF VERTEBRATE MELANOPHORE RESPONSES. Biological Reviews 17, 120–150.

Werner, Y. L. (1976). Notes on reproduction in the mouth-brooding fish Haplochromis flaviijosephi (Teleostei: Cichlidae) in the aquarium. J. Nat. Hist. 10, 669–680.

Woo, T., Liang, X., Evans, D. A., Fernandez, O., Kretschmer, F., Reiter, S. and Laurent, G. (2023). The dynamics of pattern matching in camouflaging cuttlefish. Nature 619, 122–128.

Wykes, U. (1937). The Photic Control of Pigmentary Responses in Teleost Fishes. Journal of Experimental Biology 14, 79–86.

Wykes, U. (1938). The Control of Photo-Pigmentary Responses in Eyeless Catfish. Journal of Experimental Biology 15, 363–370.

Zoond, A. and Eyre, J. (1934). Studies in reptilian colour response. I. The bionomics and physiology of the pigmentary activity of the chameleon. Philosophical Transactions of the Royal Society of London. Series B, Containing Papers of a Biological Character 223, 27–55.

