## Supplementary Materials and Methods, Figs S1-S11, Table S1 for "Marking-specific temporal dynamics of physiological color change in a cichlid fish"

### Supplementary information

**<u>Overview:</u>**



- Supplementary Materials and Methods
  - Recording and processing environment
    - Video capture chain
    - Processing on the computing cluster
  - Stage 1: Extraction of frames
  - Stage 3: Cropping to body and flank
    - Training of the pose-estimation models
    - Keypoint arbitration
    - Missing and implausible keypoints
    - Rejection of implausible crops
  - Stage 4: Scoring of the markings
    - Flank markings: ROI placement
    - Flank markings: ROI exclusion by position
    - Flank markings: marking values
    - Face markings: pupil, iris and lachrymal stripe
  - Stage 6: Signal processing and response quantification
    - Frame assembly and alignment
    - Outlier removal and side combination
    - Trace smoothing
    - Vertical-position effect and its correction
    - Slope thresholds and movement exclusion
  - Validation and sensitivity checks
    - Validation of the measurement
    - Recordings with much movement
    - First light period
    - Small first change episodes
- Supplementary figures
- Supplementary tables
- Supplementary references



#### Supplementary Materials and Methods

The sections follow the stages of the pipeline in the main text. Stages 2 and 5 are described in full there.

### Recording and processing environment

#### Video capture chain

The color camera has a 13-megapixel sensor (Sony IMX214). Each encoded frame was written with a microsecond-precision timestamp into an .mp4 container (PyAV). Motion JPEG is a lossy format, which is not ideal for color measurement (Stevens et al., 2007), but at quality 95 compression is light, the frames were never re-encoded, and the measured scale matched an independent reference (Fig. S6). Frames were decoded to 8-bit color and converted to gray for scoring (main text). Keypoints were detected on half-size JPEG copies of the aquarium part of each frame and scaled back to the full frame; all gray values were measured in the original frames.

#### Processing on the computing cluster

Stages 1–4 ran on the cluster (OpenCV 4.9.0) and wrote one export per recording (keypoint detections, ROI values, color references and movement). Stages 5 and 6 and the statistics were run locally from these exports. Stages 1–4 correspond to the six scripts of the scoring code (references, keypoints, crops, stripe position, flank ROIs, eye) and stages 5–6 to the analysis code (standardization, traces, change episodes, phases and coupling).

### Stage 1: Extraction of frames

Light onset was detected as the first frame whose mean gray value crossed the midpoint between dark and lit frames. Each cut started 12.5 s before it, which aligns the two cameras of a setup, and ended 7.5 s after the light period (80 s in total). The third light period of a session stayed on until the end of the recording, so the third cut held 62.5 s of light and no dark frames after it (75 s); traces were analyzed over the first 60 s of light in all recordings. Cuts were written without re-encoding (FFmpeg 7.1, stream copy).

### Stage 3: Cropping to body and flank

#### Training of the pose-estimation models

Training was performed using DeepLabCut 2.3.7 (Mathis et al., 2018) with a ResNet-50 backbone and TensorFlow 2.10.0. Detection used version 2.3.11 (main text). Each network was trained for 200,000 iterations from the ImageNet-pretrained ResNet-50 weights supplied with DeepLabCut, with DeepLabCut's default settings (batch size 1, standard augmentation, 95% of the labeled frames used for training) except the image scale, set to 40% instead of 80% to bring the images to a resolution better suited to training and detection, following DeepLabCut's recommendations. Besides aquarium frames, the labeled frames included frames of this species from larger aquaria, to make detection more robust. On the labeled frames held out from training (28 per network), the keypoint error was 0.8% of the eye–peduncle length in both networks (median over the keypoints of these frames).

#### Keypoint arbitration

Both networks were applied to every frame, so that each detection could be checked against an independent one and a more stable average of both could be used. Detections with a likelihood below 0.05 were discarded. Every keypoint was compared with a predicted position, which needed two shapes: the species' mean shape to make the prediction, and the fish's own shape to select the keypoints it was made from. The shape model is the mean shape of the species, from a generalized Procrustes analysis of 18,000 frames of all 29 fish with all 13 keypoints detected (of 20,000 sampled frames, the 10% whose shape lay farthest from the mean were removed; Fig. S3B). The reference shape is the fish's own shape in a recording: the median position of each keypoint over the lit frames in which the first network detected all 13, after aligning these frames to each other. Distances are given in eye–peduncle lengths (L) of this shape. The predicted position of a keypoint is where the shape model places it when fitted to the frame's other keypoints. A keypoint was left out of this fit when it lay more than 0.03 L from its position in the reference shape and more than 10 times its own scatter around that position in the recording (16 times for the three gill-cover keypoints). Such keypoints were removed one at a time, up to four per frame, so that neither a wrong detection nor a bent body or raised fin could shift the prediction. With fewer than five keypoints left, the two detections were averaged equally. Each keypoint was then resolved as follows (shares of the keypoint positions in lit frames).

- Agreement (within 0.10 L; 99.6%): the positions were averaged, weighted by $1/d^2$, where d is each detection's distance from the position predicted by the shape model (Fig. S3B; inverse-variance weighting with d as the error), so that a detection twice as far from the prediction counted a quarter as much.
- Disagreement (further apart; 0.2%): only the detection closer to the predicted position was kept.
- Only one network returned the keypoint (0.1%): that detection was kept.

When the shape model was used to predict missing keypoints (below), keypoints with a consistent relative position carried more weight (Fig. S3B); it was not used when the direction the fish faced was unclear.

#### Missing and implausible keypoints

A keypoint was discarded when, in body-normalized coordinates (eye–peduncle axis and length), it lay more than 0.07 L from its median position over the seven nearest frames in which all 13 keypoints were detected (0.11% of all keypoint positions).

A missing keypoint was copied from the nearest genuine detection, up to 10 frames (1 s) away, where there was little movement in between (dense optical flow, Farnebäck, 2003; 0.05% of all keypoint positions). Otherwise, it was followed from that detection by Lucas–Kanade point tracking (Lucas and Kanade, 1981), and the track accepted only if its patch stayed similar from frame to frame (0.08% of all keypoint positions). The detection used was in the neighboring frame for 97% of the copied and 68% of the tracked positions, and at most 4 and 10 frames away.

Keypoints still missing after gap filling were predicted from the frame's other keypoints with the shape model (Fig. S3B). This affected 0.01% of frames. In total, 0.7% of lit frames had at least one copied, flow-filled or shape-model keypoint.

#### Rejection of implausible crops

A flank crop was not scored when a connected patch of background (bright, untextured pixels) covered 8% or more of it, or when its outline was too elongated, collapsed or over-filled (aspect ratio and fill of its minimum-area bounding rectangle). Whole-fish crops were checked for background and elongation. This applied to 0.35% of the flank crops, almost always when the fish was turning or bending.

#### Stage 4: Scoring of the markings

The flank was scored in fields, upright rectangles placed side by side along the body. Each field is made up of three search areas stacked one above the other: one above, one on and one below the mid-lateral stripe, each for one ROI. There are two kinds of field. A bar field lies on a vertical bar: its upper and lower search areas hold the bar ROIs, and its middle one an ROI where stripe and bar cross, which was measured but not used. A field between two bars holds the stripe ROI in the middle and flank-control ROIs on the unmarked skin above and below it. Scoring took three steps. First, the fields were placed along the body, on the bars and between them. Second, their vertical position was set by centering them on the stripe line found in each frame. Third, one ROI was placed in each search area; with the fields in place, the search within an area lands on the marking or the unmarked skin it is meant for. At three positions it often did not, and ROIs there were left out of the marking values. The face markings were scored separately, from the pupil outward.

##### Flank markings: ROI placement

*Fields.* The central bar field was set on the detected bar nearest the middle of the flank crop; up to three bar fields were added toward the head and up to two toward the tail, each on the detected bar nearest the position predicted one bar spacing from the last, or at the prediction where no bar was detected. A bar counted as detected when the skin above and below the stripe was at least 3 gray levels darker there than half a bar spacing to either side. The spacing started at 0.177 flank lengths and then followed the fish's own bars, kept within 0.7–1.4 times that value. Placement stopped midway, along the body, between the caudal ends of the dorsal and anal fins. Fields between bars filled the gaps at their palest position (Fig. S8B). Fields that did not fit within the flank crop were not used.

*Stripe line.* The stripe's height in the flank crop varies with the position and posture of the fish, so it was found in each frame. The flank crop was rectified to relative body depth and vertical shading was removed. A $3 \times 3$ pattern of dark and pale blocks, a stripe row crossed by a bar column, was fitted near the middle of the flank (of two such fits, the lower one if its contrast was at least 0.6 times that of the better one, which keeps the line off the dorsolateral stripe), and its stripe row was followed field by field along the body (used in 92% of frames). Where this row did not run along the body with enough contrast, as with a faint stripe, or where no such pattern was found, the nearest dark row within 0.07 body depths of the expected stripe line was used (3.5%), and where there was none, the expected line itself (4.3%): at the front of the flank, the middle of the height range covered by the stripe in hand-drawn outlines (as a share of the local body depth), blended toward the tail into a line through the body keypoints.

*ROIs.* Because bar ROIs are placed on the darkest skin and could lie on the mid-lateral or the dorsolateral stripe, and flank-control ROIs on the edge of a stripe, their search areas were limited. A zone around the stripe line (half the expected stripe thickness plus up to 4% of the body depth on each side) was kept free of bar and flank-control ROIs. Upper ROIs lay between this zone and a dorsal limit 0.135 body depths below the dorsal edge, shifted with the stripe line where this lay above or below its expected position; lower ROIs between the zone and a ventral limit 0.135 body depths above the ventral edge.

Where a full-height upper bar ROI did not fit between the dorsal limit and the stripe zone (about 40% of the upper bar ROIs), it was placed directly below the dorsal limit, at its darkest and most uniform position along the body axis, and shortened so that it ended above the stripe zone, to no less than 10 pixels. The dorsal and ventral limits were replaced by the body's edge where the edge came first. Where less than 10 pixels remained between the limit and the stripe zone, or where the ROI still reached beyond the body, the bar ROI was not scored (0.2% and 2.5% of bar ROIs). Other bar ROIs that reached into the stripe zone or across a limit were moved and, if necessary, shortened in the same way.

Within its search area, each ROI started at half the area's size and was evaluated at every position. The mean gray level and the standard deviation of its pixels were each scaled to 0–1 across the positions, and the ROI was placed where the two were jointly best, with darkness (markings) or paleness (flank control) weighted fourfold relative to uniformity; positions with saturated pixels were not used. The ROI was then enlarged in steps of 0.1 up to 1.5-fold, to the size that best combined, with equal weights, low standard deviation, large size and darkness or paleness. Flank-control ROIs were placed last, between the neighboring bar fields. ROIs did not overlap.

Where a field was squeezed (little room between two bars, or a small fish), its ROIs became narrow, and a narrow ROI averages few pixels, so that its value is noisy. A stripe ROI narrower than 12 pixels was therefore widened to 12 pixels, keeping its center and height and only into skin covered by no other ROI (19% of stripe ROIs). Other ROIs were not widened, because only for the stripe does sideways lie along the marking.

The agreement of the dorsolateral with the mid-lateral stripe (main text) was measured in ROIs placed by hand and tracked in 20 recordings from 20 fish (Pearson r over time, lowest and highest recording 0.93 and 0.998).

#### Flank markings: ROI exclusion by position

Where two markings meet or overlap, or where a marking does not extend, the ROI search can place an ROI fully or partially on a neighboring marking or on unmarked skin. This is most likely to happen at three positions, and ROIs there were left out regardless of their values (Fig. S4); no other ROIs were left out by position:

- Lower flank-control ROI behind the central bar field, in all frames: it often lay on the posterior bars, which widen and merge below the stripe in many fish (Fig. S4B,C).
- Front-most bar field, in frames in which its center lay less than 2% of the flank length behind the pelvic-fin origin (keypoint 10; 57% of frames): there the field often lay in front of the first bar, and its ROIs were placed on the stripe edge, the pectoral fin or pale skin.
- Posterior flank behind the anal-fin line: the flank-control ROIs and the stripe ROIs whose center lay behind a line half the body depth in front of the caudal base of the anal fin (keypoint 11). Where the posterior bars merge, mainly in males, the flank-control and stripe ROIs lie on the bars (Fig. S4B). The line was applied to all fish alike; counted over all frames, it left out 19% of the lower-row flank-control ROIs and 21% of the stripe ROIs.

#### Flank markings: marking values

*ROI positions across frames.* ROIs were compared across frames by their position on the fish: the field, counted from the central bar field, and the place within it (above, on or below the stripe line). The central bar field was set in each frame on the bar nearest the middle of the flank crop, which in some frames was a neighboring bar. Fields were therefore counted from the bar on which the central field lay in most frames of the camera side, so that a position is the same place on the fish in every frame; a frame's central field was taken to lie on a neighboring bar when its ROIs lay half a bar spacing or more from their median place along the flank crop.

A marking's value in a frame is the mean over its ROI positions. ROI positions differ in intensity, so a position scored in only some frames makes the marking's value jump. An ROI position therefore entered a marking's value on a camera side only if it was scored in at least 90% of that side's frames. Its gaps of one frame were filled by linear interpolation where two scored frames lay on either side, and gaps of two frames where three did. The face regions have no ROI positions and were not filled. A flank marking or the flank control was given a value only in frames with at least two ROIs.

#### Face markings: pupil, iris and lachrymal stripe

The pupil is a dark ellipse inside the paler iris; its edge was found in four steps.

(1) Size: because the pupil does not constrict in light (Kröger et al., 1999), its size was taken as fixed per recording, as the median long axis of ellipses fitted to the pupil's edge in every fifth frame. The eye can rotate, which changes the outline of the pupil in the image but not its long axis.

(2) Position and shape: in each frame, the pupil was the ellipse, centered within 0.02 standard lengths of the eye keypoint, along whose outline the gray level stepped from dark inside to pale outside in the most directions, the wider of similar ellipses being preferred. Its long axis was held at 0.90–1.12 times the recording's size, so that dark skin or shadow at the edge of the pupil could not change its size from frame to frame; its short axis could shrink to half the long axis, because a pupil seen at an angle looks narrower but not shorter.

(3) Check: so that the iris ring was not placed around a wrongly fitted pupil, the rim of this ellipse was checked in 48 directions on the image blurred with a Gaussian of 1 pixel s.d., comparing the gray level 2 pixels inside the ellipse with 1 pixel outside: a direction counted fully when the inside was dark (at most 18 gray levels above the 25th percentile of a 21 × 21-pixel patch around the eye keypoint) and the outside at least 8 gray levels paler, and in proportion for smaller steps. Frames in which the 48 directions averaged less than 0.75, that is, the rim was missing over more than a quarter of the circumference (mostly where the pectoral fin lay across the pupil or the eye faced the camera at a steep angle), or in which the eye lay at the edge of the head crop, were left out for all face markings (0.7% of lit frames).

(4) Refinement: to place the edge more precisely, the ellipse was refitted to the steepest dark-to-pale step in each of 72 directions, and the refit replaced it if its long axis stayed within 0.86–1.16 times the recording's size. The ellipse was then enlarged by 3.5 pixels, from the steepest step to the outer side of the dark rim, so that the iris ring measured outside it contained no pupil pixels.

The wedges of the intraorbital stripe (Fig. S5) were centered on an axis tilted 15° from the dorsoventral axis (dorsal wedge toward the tail, ventral wedge toward the mouth).

The region of the lachrymal stripe was a quarter circle with its straight upper edge toward the eye, its corner at the back and its arc facing forward and down. The line along which the stripe runs from the pupil center met the middle of the upper edge at a right angle. The upper edge lay 0.26 eye–operculum distances from the pupil center, so that the region did not cut into the eye, and the radius was 0.143 of this distance (median over the recording). The direction of the line was taken from the fish itself, as

36° in front of the line from the pupil center to the suboperculum keypoint (keypoint 8), limited to 112–132° from the eye–operculum line. It was set once per recording, as the median over its frames.

On the first lit frame the iris read paler than on lit frames 4–10 (median over camera sides 1.5 gray levels, about five times the usual change between consecutive frames), on the second 0.6, and from the third on as on lit frames 4–10. On these frames the eyes were turned slightly upward in their sockets, and then turned down to their usual position for the light period. All frames were kept.

#### Stage 6: Signal processing and response quantification

##### Frame assembly and alignment

Marking intensities, color-reference intensities and movement data were combined per frame. The light period ran from the first to the last frame in which the white reference lay within 3 gray levels of its most frequent value in the recording (its level in full light); the partially lit frames before and after it were left out. Frames were then renumbered from light onset, which also aligns the left and right videos, whose starts differ slightly.

##### Outlier removal and side combination

Frames more than a modified z-score of 2.5 from a Savitzky–Golay baseline (31 frames, order 2) and at least 1 unit from it (about two camera gray levels) were replaced by the baseline value (per camera side and trace, median 4.5% of frames; interquartile range, IQR, 1.3–9.5%). During a fast change, many consecutive frames lie off this baseline and would be replaced by it, which would flatten the change. In runs of five or more flagged frames, a frame was therefore kept if it lay on the straight line between the clean frames on either side of the run. The traces of the two sides agreed well in shape (Pearson r, median over recordings 0.84–0.98 depending on the marking; 0.90–0.98 in recordings in which the marking changed by at least 10 units).

The offset between the sides was the median, over consecutive 100-frame windows, of the left-minus-right difference in frame pairs in which neither side lay in such a run of flagged frames. Half of it was subtracted from the left trace and added to the right. The combined value of a frame is the mean of the two sides, or the other side where one lay in such a run; frames scored on one side only were left out (0.7%). In 5 of the 477 recordings only one camera side had a usable video, and it was used alone.

##### Trace smoothing

The Kalman filter (main text) was a constant-velocity model with its process noise set to 0.01 times its measurement noise; only this ratio sets how strongly it smooths. With this setting it removes noise that reverses within a few frames but keeps real changes. Because the small fluctuations left in the Kalman trace produced repeated spurious crossings of the slope threshold, the trace was re-smoothed by a least-squares fit balancing closeness to the Kalman trace against sharp frame-to-frame steps, without moving any frame further from the Kalman trace than about twice the local noise. Frames without a value were not filled: the filter ran on the real frame times and the frames stayed missing in the trace. Because smoothing spreads a change over time, the start of an episode can be placed too early when the change begins some time after light onset from a steady level, similarly for all markings.

##### Vertical-position effect and its correction

Fish read paler the lower they are in the aquarium (main text). The cause was found on an 18% gray card (Keldan Neutral Gray) standing in the water, filmed in the same setups (4 videos): its lower part reads brighter, stepping up about 2 cm above its lower edge (1.9–2.5 cm) and reading 9–18% brighter (ranges over the videos) than the top of the card in its lowest centimeter (Fig. S7C), the reflection of the brightly lit floor. On the fish this adds light to every marking by a similar amount (Fig. S7D); a fade during sinking was detected in 171 of the 954 flank traces, 99 of which the correction removed. In the other 72 the trace still began with a smaller fade (median over these traces 68% of the uncorrected one), in 42 of them no longer during the sinking. Vertical position was the depth of the fish's body midpoint (mean of the eye and caudal-peduncle keypoints) below the aquarium rim, averaged over the two camera sides and converted to cm with the size references (Fig. S1). The correction was applied to the cleaned, combined traces, before smoothing. It turned a rise of the fish into a false fade in at most 15 traces (Fig. S7E).

##### Slope thresholds and movement exclusion

The vertical-position correction removes fluctuations shared with the flank control and so lowers the slopes; the corrected traces were therefore given their own slope thresholds (bars: 0.34 units $s^{-1}$ uncorrected, 0.28 units $s^{-1}$ corrected). Movement was measured as the mean optical-flow magnitude over the aquarium image (Farnebäck, at half resolution), and a frame counted as moving when either camera side was moving. Left out of the threshold estimation were bursts of fast movement (above 1.5 pixels per frame, peaking at ≥ 2.5, lasting at least 2 frames) and all frames of recordings in which such bursts made up at least 15% of frames, as these fish kept moving between bursts (21.9% of frames, 95 recordings). All frames of all recordings were then classified with these thresholds. No recording was excluded for movement. For some markings the knee is not sharply defined: the bend of the slope distribution (the knee criterion of the Kneedle method) stays within 1% of its sharpest over a range of slopes (for the uncorrected stripe 0.44–0.73 units $s^{-1}$). The slope threshold was therefore set at the middle of this range (0.59 units $s^{-1}$ for the uncorrected stripe), and all tests were repeated with every slope threshold at its lower and at its upper end (Table S2).

#### Validation and sensitivity checks

##### Validation of the measurement

ColorChecker videos were recorded in every setup at the start and at the end of each recording day, with the chart facing each camera in turn. The 55 videos in which the chart was detected in at least 6 frames and its neutral patches gave a linear fit ($R^2 \geq 0.99$) were used. The patches were located with the Macbeth ColorChecker detector (CCheckerDetector, Marrero Fernández et al., 2019) of the mcc module of OpenCV (4.10.0). Each of the 24 patches was sampled as the mean gray value over the central 60% of its cell. The neutral patches gave the camera's linearity (Fig. S6A) and the lightness (CIE L*) of the white and black references attached to the setup (Fig. S6B). A third, gray reference card is measured in every recording but not used in the standardization, and so checks the scale independently: the white-to-black interpolation places it at L* 75.56 ± 1.50 (mean ± s.d., n = 159 sessions, each of one fish on one day), against its ColorChecker-calibrated value of 75.47 ± 1.42 (*n* = 55 calibration videos). The references bracket the pooled range of the markings, across which the camera response is linear (Fig. S6C). The references were stable per camera (coefficient of variation at most 1.1% for white and 3.6% for black; $n$ = 317 videos; Fig. S6D) and across recording days (Fig. S6E). Cameras differed in absolute reading by up to about 9 gray levels, which the standardization of stage 5 removes.

On the fish, the flank control showed an offset between cameras (s.d. of the mean level per camera 1.7 units), which the side combination removes from the combined trace, and a modest difference between setups (s.d. of the mean level per setup 1.4 units), which is not expected to bias comparisons because fish were assigned to setups at random from day to day (28 of 29 fish were recorded on every setup). The reference cards are in air while the fish is imaged through glass and water, so marking values are indicative rather than absolute; this is common to all markings and recordings.

The ROI search takes the darkest skin for the markings and the palest for the flank control, so a small positive marking contrast remains even on a fully paled fish: the paling floor (Methods). We measured it in the 50 recordings with the palest flank (12 fish), in 20 frames per recording spread over its range of flank contrast. In each frame we compared the difference between the markings (the range of the stripe, bar and flank-control values) with the contrast the ROI search yields on unmarked skin: in each flank-control search area, the difference between the darkest ROI of the search and the palest, the one scored. As the fish paled, the difference between the markings fell, while the difference on unmarked skin stayed about constant (Fig. S8C). Its median in frames in which the markings differed by less than 4 units, 2.5 units, was taken as the paling floor. It is close to the difference between two pieces of unmarked skin in the same frame: neighboring flank-control ROIs of the same row differed by 1.6 units over all 949 camera sides and by 2.0 units in frames with the flank pale (markings within 5 units of each other; median per frame, then over every fifth lit frame). We therefore consider a flank marking (stripe, bars) fully pale when it lies within 2.5 units of the flank control.

The flank control itself carries melanophores. Its level differs between fish (median over recordings per fish 19.6–36.3 units, lowest and highest fish), increasing with body size (Pearson $r$ of the per-fish median with standard length 0.77, $n = 29$ fish, $P < 0.001$) and higher in males than in females (median across fish of the per-fish medians, 26.6 vs 21.9 units; 17 males, 9 females; Mann–Whitney $U = 138$, $P = 0.0010$), but it is stable within fish, between its two sides (Pearson $r$ of the mean level per fish 0.96, $n = 29$ fish), between recording days (s.d. of the daily means per fish, median over fish 1.4 units) and within recordings (s.d. over time, median over recordings 0.61 units; absolute change from the first to the last 10% of frames, median over recordings 0.98 units, against 3.4–10.0 units in the markings, lowest and highest marking).

#### Recordings with much movement

Movement adds noise through motion blur, less precise keypoints and, probably most of all, changes of posture: a fish that rolls about its body axis turns its flank toward or away from the light from above. All tests were therefore repeated without the 95 recordings in which at least 15% of frames fell in movement bursts (382 of 477 recordings left; Table S2).

#### First light period

In the first light period of each session, the preceding darkness followed handling in dim light rather than a light period, and the flank markings started darker, so all tests were repeated without it (Table S2).

##### Small first change episodes

Small first change episodes may arise from movement or measurement noise rather than color change. Of the 1774 first change episodes of the four markings, 332 (19%) were smaller than the paling floor (2.5 units). Compared with larger episodes, they were short (median over episodes 2.3 vs 8.5 s) and went in the fish's usual direction about as often as against it (45–55% of episodes, lowest and highest marking, against 77–84% of the larger episodes), both as expected from noise. All first-episode tests were therefore repeated without them (Table S2).

#### Supplementary figures

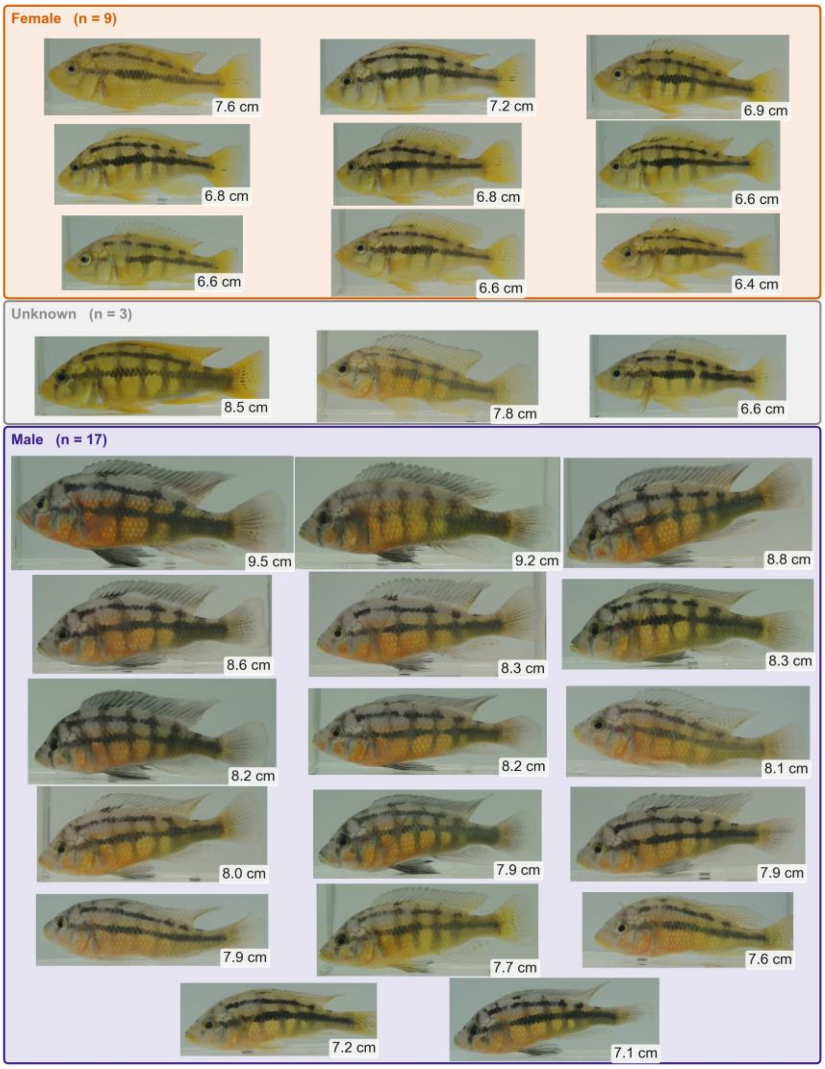


**Fig. S1. Sexual dichromatism.** Lateral photographs of all 29 fish in the study, grouped by sex: female ($n$ = 9), unknown ($n$ = 3), male ($n$ = 17). Each fish labeled with its standard length (cm); images scaled to size (6.4–9.5 cm range); photographs of fish facing right are mirrored so that all fish face left. Males are larger and have red pigmentation on face and flank, blackened pelvic fins and a gray dorsum. Fish without clear male or female coloration were recorded as unknown. Standard length was measured from the video recordings as the distance from the upper-lip keypoint to the peduncle keypoint (Fig. S3A), taking the median over the lit frames of each camera side and the mean over each fish's camera sides, and scaled from pixels to cm using the distance between the leftmost and rightmost ArUco tags on the suspension (6 cm size reference).

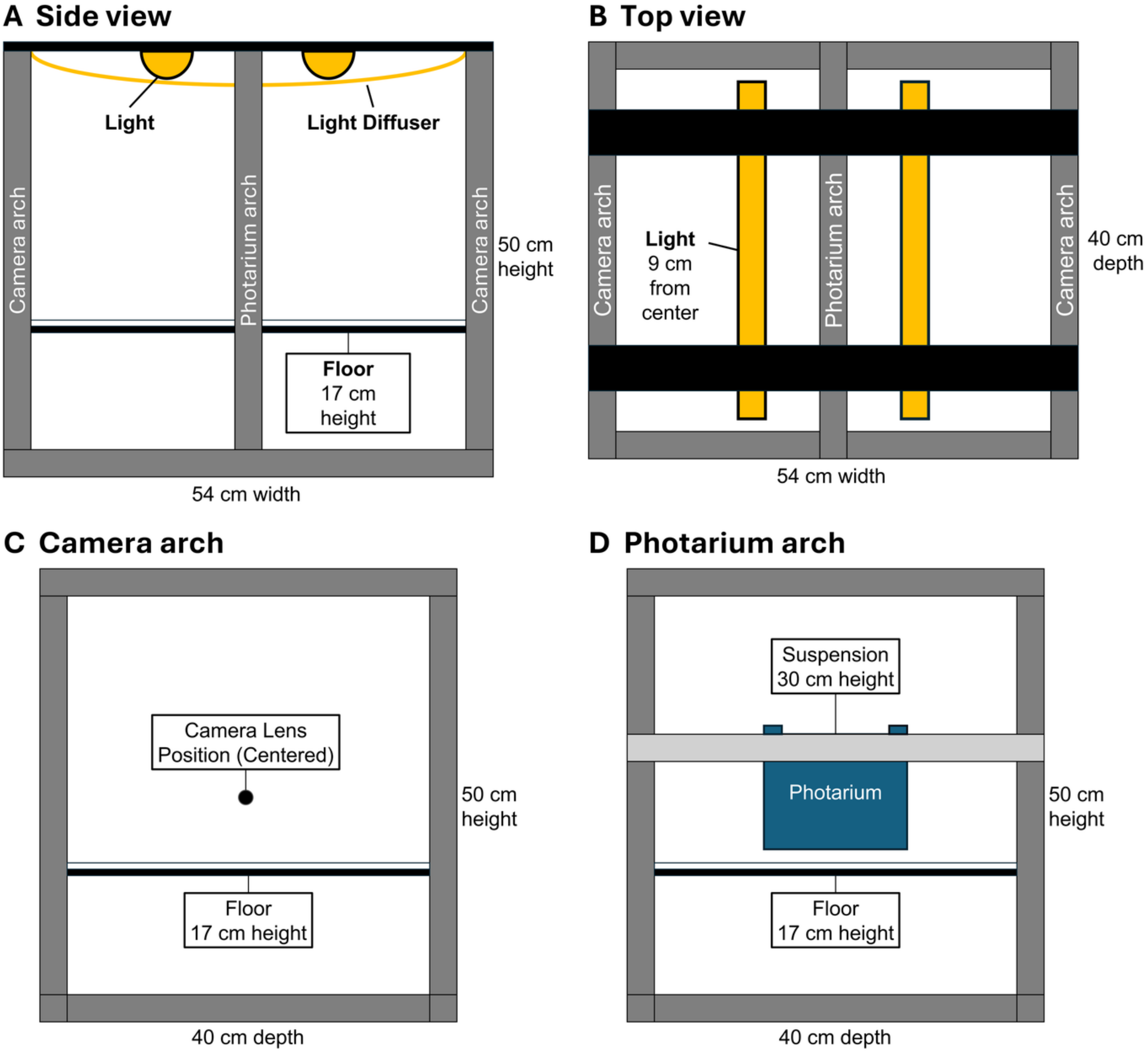


**Fig. S2. Setup schematic.** Schematic of one of the three experimental setups (drawn to scale; dimensions as labeled), used in parallel during recording sessions. (A) Side view of the three-arch design: the two outer arches carry the cameras and the middle arch carries the aquarium (Photarium), with two commercial LED under-cabinet lights and a light diffuser fabric illuminating it from above. (B) Top view showing attachment and positioning of the lights, running front to back 9 cm either side of the center line. (C) Camera arch, one per side: the lens sits centered in the arch, so that one OAK-D-Lite-AF camera views each lateral side of the fish. (D) Photarium arch, in the middle of the setup: the aquarium hangs from suspension plates (clear plastic) that rest on fixed guide rails, 30 cm above the setup floor, so that it can be moved in and out without changing its position. The frame is 54 cm wide, 40 cm deep and 50 cm high, with the floor 17 cm above the base. Aluminum profiles are shown in gray. Black plastic strips were used on top to carry the lights and other electronics as well as to support the floor. Floor and walls were all clad in white cardstock.

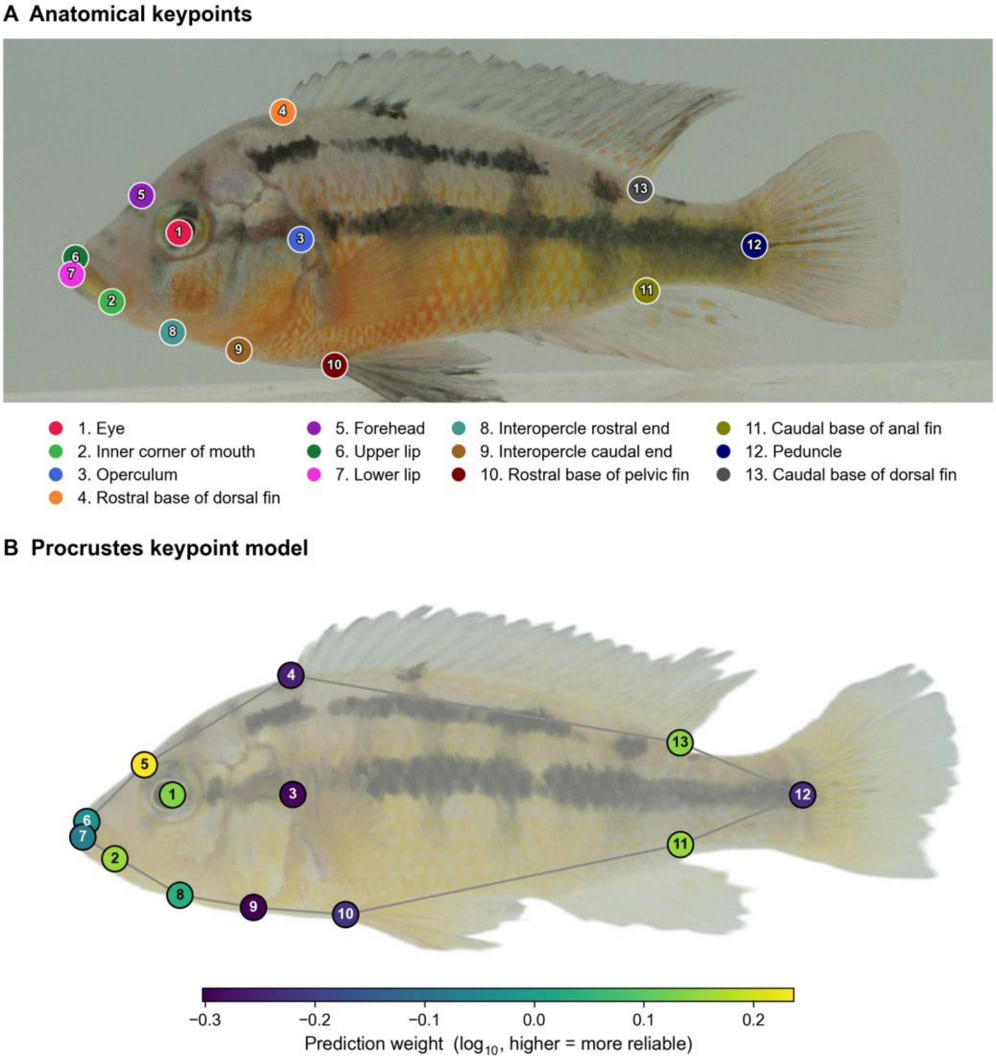


**Fig. S3. Anatomical keypoints and shape model.** (A) The 13 keypoints detected by the pose-estimation models, on an example fish. The flank crop is based on keypoints 4, 10, 11, 13 and 12; the whole-fish crop additionally uses keypoints 5, 6, 7, 8 and 9. (B) Shape model (Supplementary Materials and Methods, 'Keypoint arbitration'): the mean shape of the 13 keypoints after generalized Procrustes alignment, shown head-left with the body outline they define (gray). Color gives each keypoint's prediction weight (the inverse of its residual variance across the aligned shapes, normalized to a mean of one, on a log10 scale): keypoints that keep a consistent relative position (yellow) carry more weight when the model predicts missing keypoints than variable ones (purple).

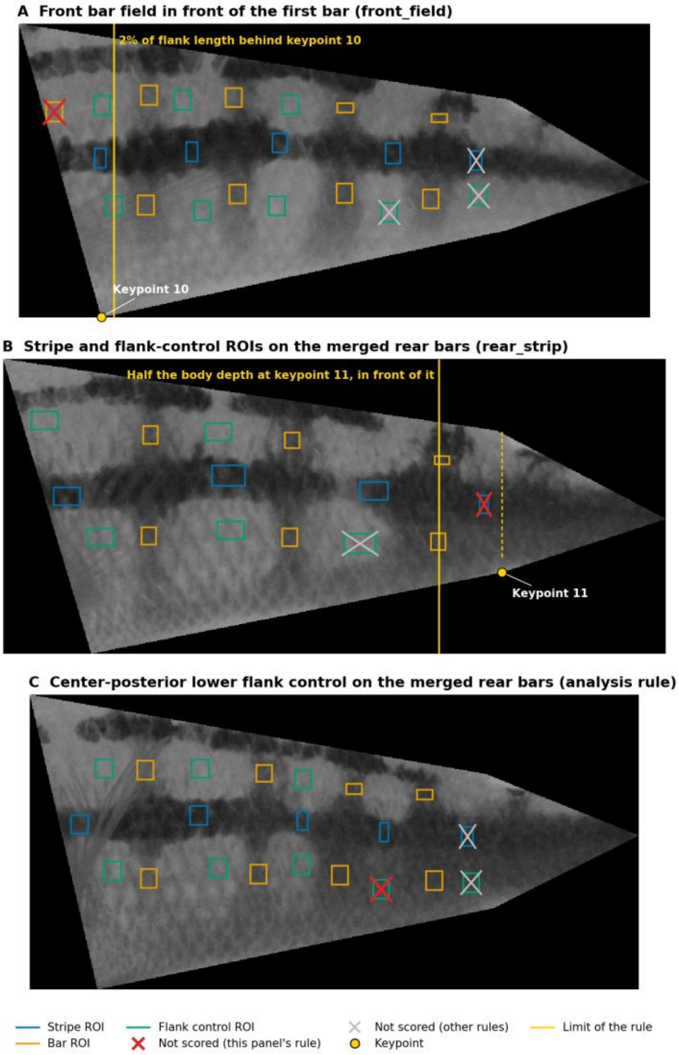


**Fig. S4. Flank positions left out of the scoring.** Flank crops at about 15–30 s after light onset with the scored ROIs (blue, stripe; orange, bars; green, flank control). Red X, ROIs left out by the rule shown in the panel; gray X, ROIs left out by the other rules (neither is scored); yellow, the keypoint each rule refers to and the limit it sets (line). (A) Front bar field without a bar: in front of the limit 2% of the flank length behind the pelvic-fin origin (keypoint 10), the front-most bar field often contains no bar, and its ROIs are then placed on the stripe edge or on slightly darker spots in the pale skin. (B) Merged bars on the posterior flank: behind the limit half the body depth in front of the caudal base of the anal fin (keypoint 11; dashed line), the flank-control and stripe ROIs lie on the broad dark area into which the posterior bars merge. (C) Center-posterior lower flank control on the merged posterior bars: this ROI often lies on the merged bars rather than on unmarked skin and is left out in the analysis.

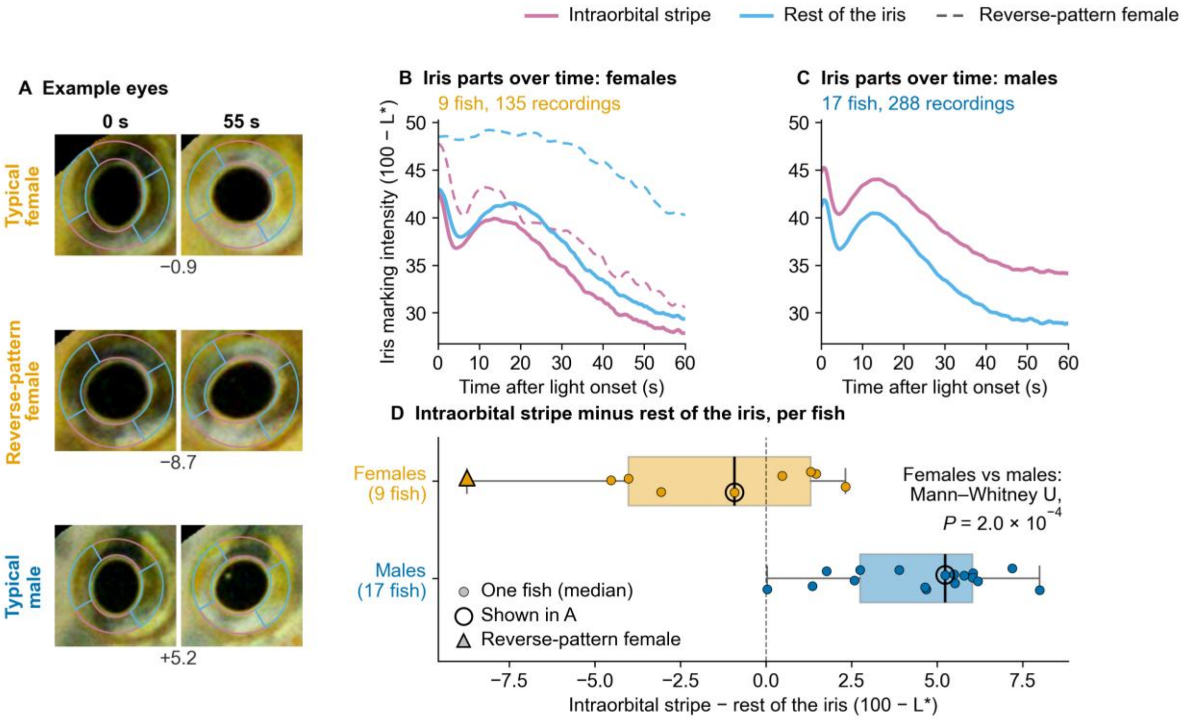


**Fig. S5. The intraorbital stripe.** (A) The eyes of three fish at 0 s and 55 s after light onset: a typical female and male (the fish closest to their sex's median in D; ringed in D) and between them the female with the reverse pattern (triangle in D; 6 recordings on 2 days) in her recording with the strongest reversal. At 55 s the iris of the typical female is evenly pale, the male still shows the intraorbital stripe, and in the female with the reverse pattern the rest of the iris is the darker part. The value below each row is that fish's value in D. Outlines mark the scored regions: the intraorbital stripe (pink; two opposed 90° wedges of the iris ring, at the same fixed angles for every fish) and the rest of the iris (blue). (B, C) The intraorbital stripe and the rest of the iris over time in females (B, 9 fish, 135 recordings) and males (C, 17 fish, 288 recordings); the two parts follow the same time course. Dashed lines in B: the female with the reverse pattern (2-s running mean), whose intraorbital stripe was paler than the rest of the iris (−8.7 units) and faded about twice as much. (D) The intraorbital stripe minus the rest of the iris, per fish, averaged over both camera sides and the light period of each recording, then the median over the fish's recordings. Median across fish: males +5.2 units (17 fish), females −0.9 units (9 fish); two-sided Mann–Whitney U test (*P* in D). In D, boxes show the median and interquartile range across fish; whiskers extend to the most extreme values within 1.5 times the interquartile range.

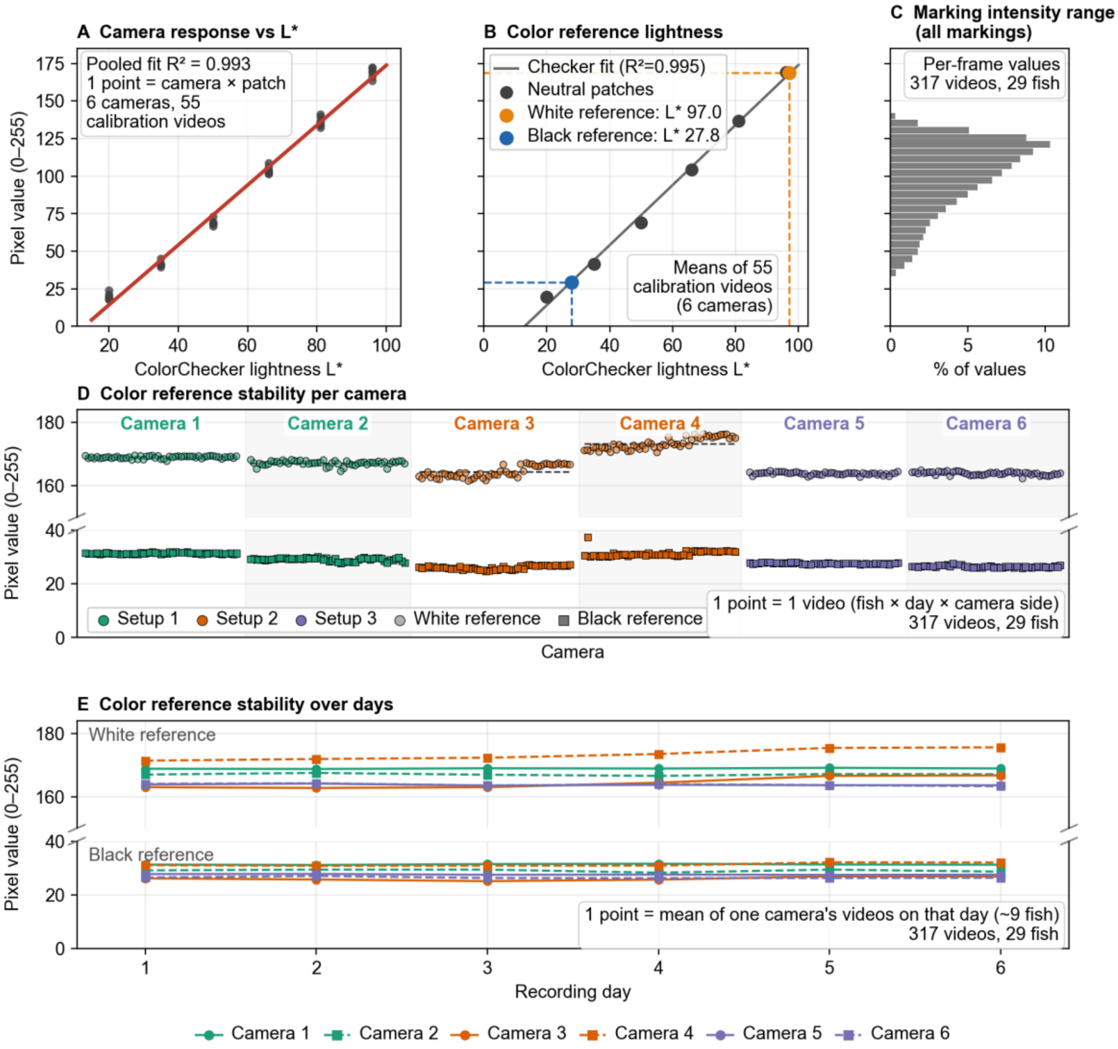


**Fig. S6. Camera calibration.** (A) Camera response against the ColorChecker neutral ramp: the pixel value (8-bit, 0–255) is linear in the patches' CIE lightness $L^*$ (each camera's own fit $R^2 \geq 0.994$; A shows the pooled fit, $R^2 = 0.993$; 55 calibration videos from 6 cameras), which is the basis for reading marking intensity as a lightness. (B) Lightness of the white and black references permanently attached to the setup, read off the ColorChecker-calibrated line ($L^*$ 97.0 and 27.8; luminous reflectance 92% and 5%). (C) The pooled range of the four markings and the flank control (per-frame pixel values), which lies between the white and black reference levels shown in D and E. (D) Stability of the color references per camera, one point per video (one camera side of one recording session; 317 videos from 29 fish); dashed lines, each camera's mean; the gray bands separate the cameras. (E) Their stability across the six recording days: the daily mean of each camera's videos (about 9 fish per camera and day).

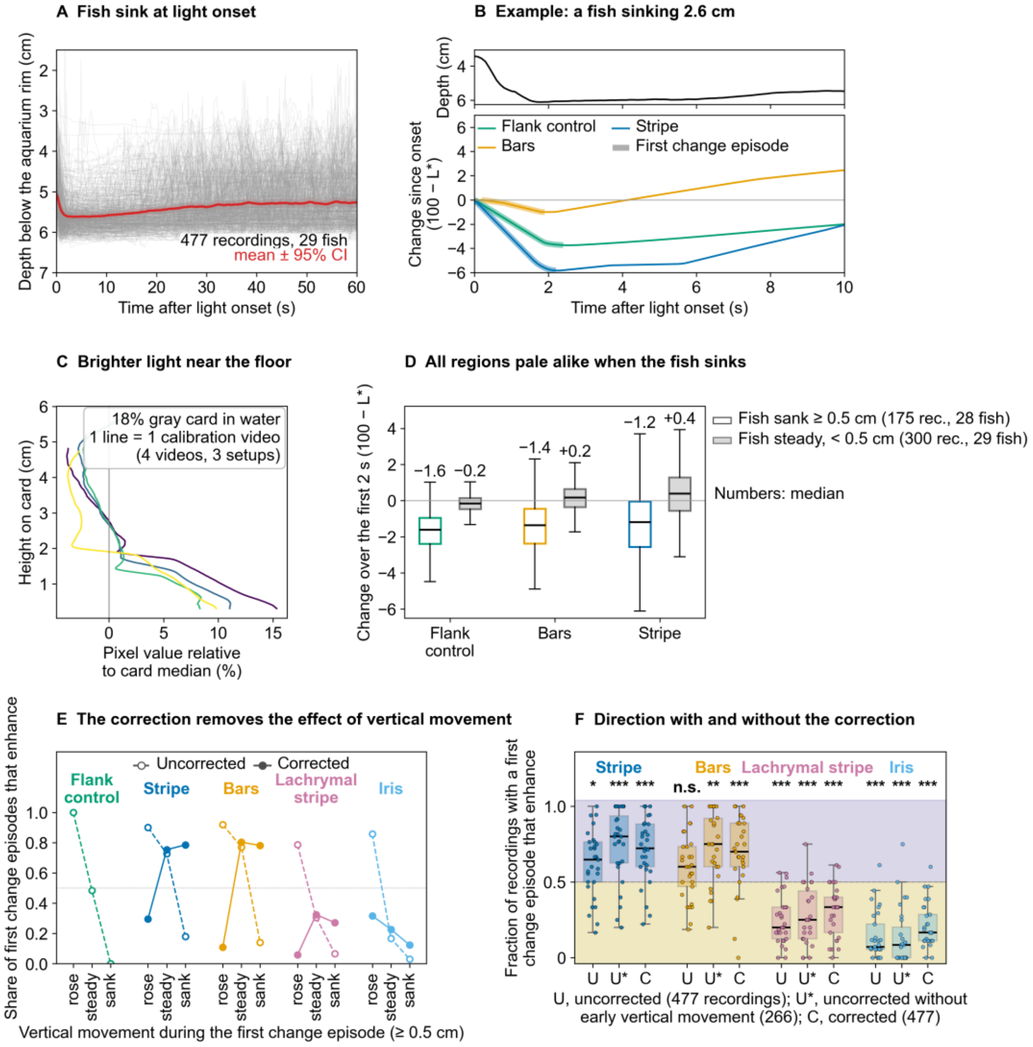



**Fig. S7. Vertical movement of the fish, light near the aquarium floor, and the correction with the flank control.** (A) Depth of the body midpoint below the aquarium rim, one gray line per recording (477 recordings, 29 fish); red, mean over fish ± 95% CI. (B) A recording in which the fish sank by 2.6 cm within 3 s: depth (top) and the change of the flank control, bars and stripe since light onset, uncorrected (bottom; thick, first change episode). (C) Gray card standing in the water: pixel value per image row relative to the card's median, against the height above its lower edge (4 calibration videos). (D) Change over the first 2 s of light in recordings in which the fish sank by at least 0.5 cm (open boxes) or moved by less than 0.5 cm (gray boxes); numbers, medians over recordings. The paling caused by sinking (sinking minus steady fish) was similar in all regions (94–114% of the flank control’s). (E) Share of first change episodes that enhance when the fish rose or sank by at least 0.5 cm during the episode, or stayed steady; open symbols, uncorrected; filled symbols, corrected (anchored marking intensity; the flank control, the reference for the correction, as measured). (F) Direction of first change episodes (Fig. 3C) on the uncorrected traces, on the uncorrected traces without the recordings in which the fish moved vertically by at least 0.5 cm within 2 s during the first 10 s of light (sensitivity check iv), and on the corrected traces, shown as in Fig. 3C; stars, two-sided sign test against 0.5, Holm-corrected across markings ($*P < 0.05$, $**P < 0.01$, $***P < 0.001$; n.s., not significant). Boxes show the median and interquartile range (D, across recordings; F, across fish); whiskers extend to the most extreme values within 1.5 times the interquartile range. All tests are listed in Table S2.

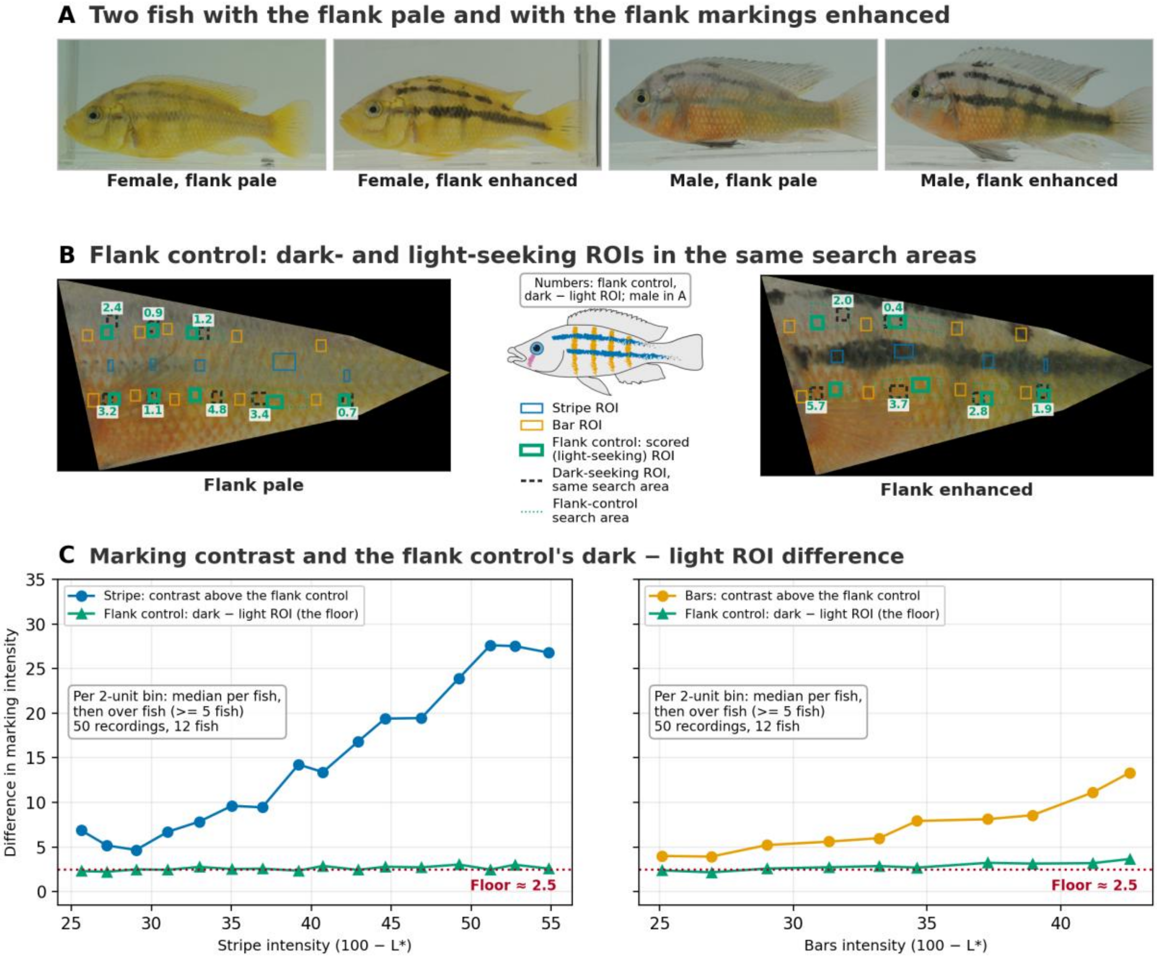


**Fig. S8. The paling floor.** (A) A female and a male, each photographed with the whole flank pale and with the flank markings enhanced (the stripe strongly, the bars slightly). (B) The flank ROIs on a frame with the flank pale (left) and one with the flank markings enhanced (right) of one recording of the male in A: stripe ROIs (blue) and bar ROIs (orange); for the flank control, the scored ROI, which the search places on the palest skin of its search area (green, solid), the darkest ROI of the same search in that area (black, dashed) and the search area (green, dotted), with the difference between the two printed. (C) For the stripe (left) and the bars (right), the marking's contrast above the flank control (blue, orange) and the flank control's dark − light difference (green), binned in 2-unit steps of the marking's own intensity (median per fish within a bin, then over fish; bins with at least 5 fish; 50 recordings from 12 fish). As a marking pales, its contrast falls toward the flank control's difference, which stays near 2.5 (red dotted line: its median in frames in which stripe, bars and flank control differed by less than 4 units). Two neighboring flank-control ROIs on unmarked skin differ by slightly less (1.6 units over all 949 camera sides, 2.0 units in frames with the flank pale; median per frame, then over every fifth lit frame).

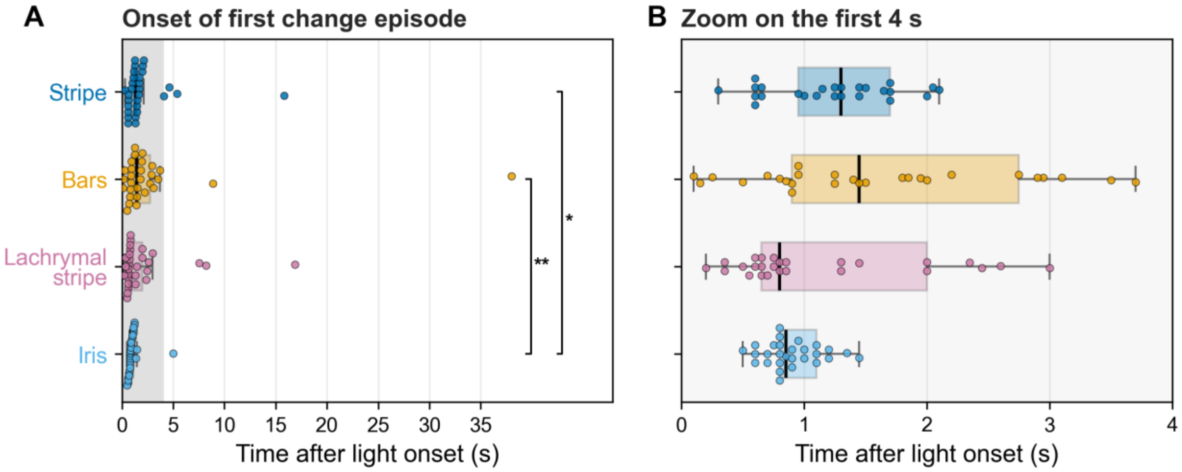


**Fig. S9.** Response onset per marking. (A) Start of the first change episode after light onset, one dot per fish (median over its responding recordings; $n = 29$ fish); boxes, median and quartiles over fish; whiskers, 1.5 × the interquartile range; brackets, the pairs with $P < 0.05$. (B) The first 4 s (gray area in A); fish with a later onset are not shown (stripe 4, bars 2, lachrymal stripe 3, iris 1). Medians over fish: stripe 1.30 s, bars 1.45 s, lachrymal stripe 0.80 s, iris 0.85 s; 9, 11, 17 and 21 of 29 fish started within 1 s. Across the four markings onset did not differ significantly (Friedman $\chi^2 = 7.1$, $df = 3$, $P = 0.068$). Pairwise comparisons (Wilcoxon signed-rank, Holm-corrected over six pairs): the iris started before the bars ($W = 59$, $P = 0.0062$) and before the stripe ($W = 85$, $P = 0.016$); all other pairs $P \geq 0.55$.

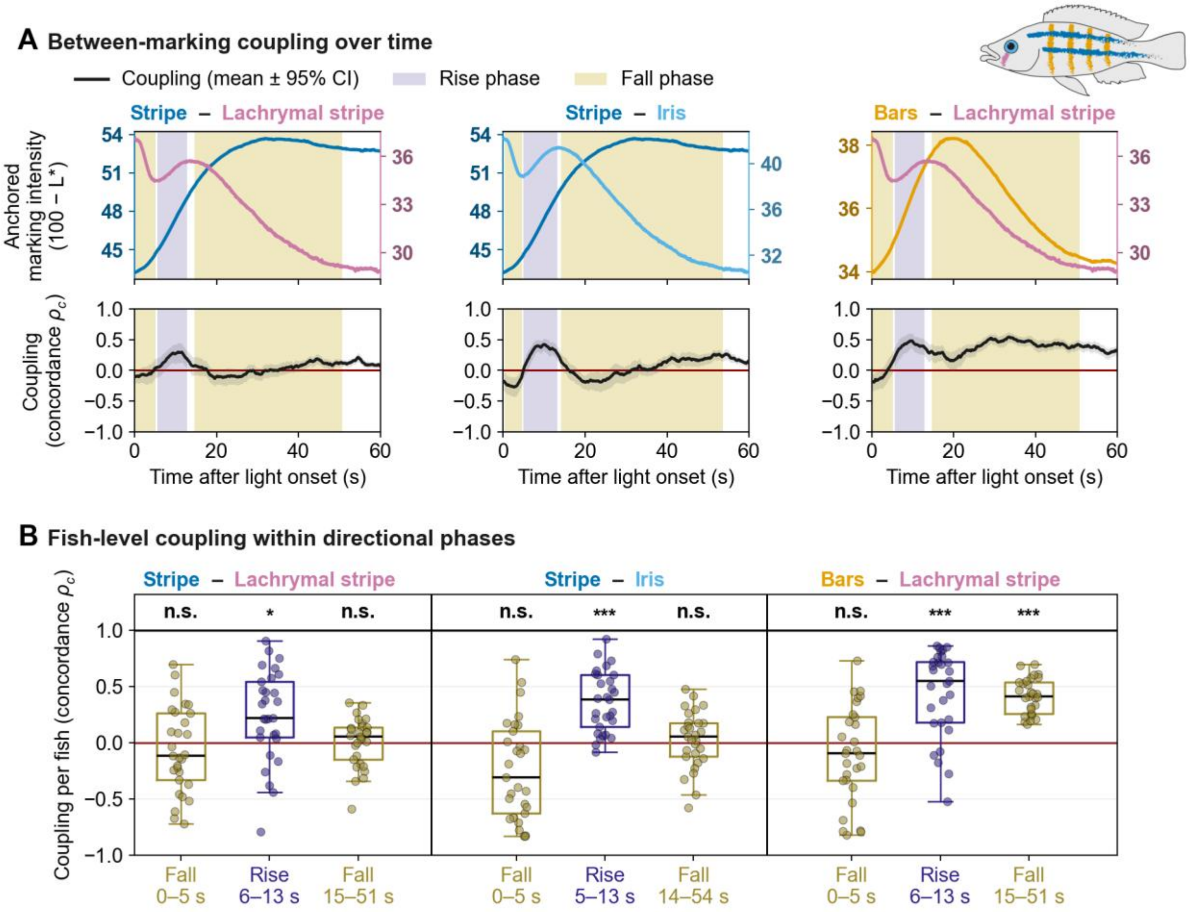


**Fig. S10. Between-marking coupling for the three pairs not shown in Fig. 5.** Layout and methods as in Fig. 5. (A) Average trajectories of the two markings on separate y-axes, above the coupling trace: windowed concordance ρc computed in 5-s sliding windows per recording, taken as the median per fish and then averaged across fish (mean; shaded = 95% bootstrap CI over fish). The dark red line marks zero coupling and the shading marks the rise and fall phases of the more structured marking of each pair. (B) Fish-level coupling per phase, one value per fish ($n$ = 29 fish), tested against 0 (no coupling) by two-sided Wilcoxon signed-rank test (Holm-corrected). The pair × phase tests of Figs 5 and S10 gave the same results with 3-s and 8-s windows.

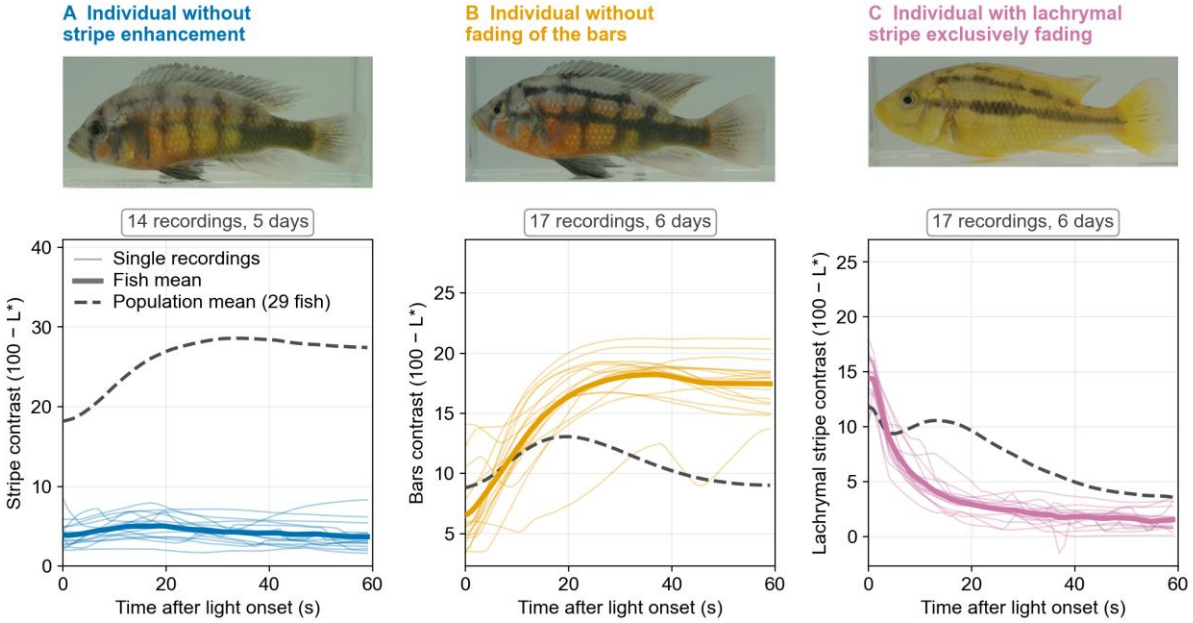


**Fig. S11. Individual atypical response types.** Three individuals whose response departs from the cohort pattern, each shown with a photograph of the fish and its own mean trajectory (bold, with its single recordings as thin lines) against the population mean (dashed; 29 fish); the number of recordings and recording days of each fish is given above its plot. Photographs of fish facing right are mirrored so that all fish face left. (A) An individual without stripe enhancement. (B) An individual without bar fading. (C) An individual whose lachrymal stripe shows only the initial fade. Traces show marking contrast, the distance of each marking above the flank control (Eqn 2 of the main text).

**Movie 1.** Exemplary color change response to light after darkness. The recording shown in Fig. 2, cropped to the fish and shown above its anchored marking-intensity traces (as in Fig. 2; file Movie_1.mp4; 1024 × 720 px, H.264).

### Supplementary tables

**Table S1. Light intensity across camera positions.** Illuminance was measured with an LT300 light meter (Extech Instruments, Nashua, NH, USA; resolution 0.01 lux) with the probe attached to the outside center of each aquarium's ArUco field, facing the camera. This type of attachment and orientation was chosen to approximate the position and field of view of the eye of the fish. For each of the six camera positions (left and right side of the three setups), the aquarium was moved in about 1-cm steps across its about 5 cm range of travel, giving five readings (Pos. 1 = rightmost to Pos. 5 = leftmost, from the camera's perspective) in the light period and the dark period. In the dark period the meter showed 0.00 or 0.01 lux, its resolution limit, and the value shown most of the time is given (darkness, ≤ 0.01 lux).

| Light intensity in lux | | | | | | | | | | |
|---|---|---|---|---|---|---|---|---|---|---|
| Camera | Light period | | | | | Dark period | | | | |
| | Pos. 1 | Pos. 2 | Pos. 3 | Pos. 4 | Pos. 5 | Pos. 1 | Pos. 2 | Pos. 3 | Pos. 4 | Pos. 5 |
| Setup 1, left | 1699 | 1704 | 1711 | 1701 | 1711 | 0.01 | 0.01 | 0.01 | 0.01 | 0.01 |
| Setup 1, right | 1834 | 1830 | 1812 | 1798 | 1793 | 0.01 | 0.01 | 0.01 | 0.00 | 0.01 |
| Setup 2, left | 1788 | 1773 | 1742 | 1717 | 1695 | 0.01 | 0.00 | 0.01 | 0.00 | 0.01 |
| Setup 2, right | 1895 | 1913 | 1906 | 1913 | 1917 | 0.01 | 0.01 | 0.01 | 0.01 | 0.01 |
| Setup 3, left | 1554 | 1599 | 1582 | 1569 | 1547 | 0.01 | 0.00 | 0.01 | 0.01 | 0.01 |
| Setup 3, right | 1580 | 1586 | 1578 | 1563 | 1564 | 0.01 | 0.01 | 0.00 | 0.01 | 0.01 |

**Table S2. Complete statistical results for Figs 3–5, S5, S7, S9 and S10 and for the checks reported in the text (coupling window, phases derived without the tested fish, flank-control level).** Every test behind the significance stars in the figures, with the statistic, degrees of freedom, *P* value and Holm-adjusted *P* value, sample size and a standardized effect size. Each row carries a Friedman chi-square, a Wilcoxon signed-rank W, a Mann–Whitney U, a sign-test count or a Pearson r as appropriate, with Kendall's W (Friedman), rank-biserial r (Wilcoxon) or the signed proportion (sign test) as the effect size. The Fig. S7F rows repeat the sign tests of Fig. 3C on the uncorrected traces, with all recordings and without the recordings with early vertical movement (sensitivity check iv). In the sign tests *n* is the number of fish whose share of enhancing first episodes is not exactly 0.5. Pairwise *P* values quoted in the main text are the Holm-adjusted ones. The last six columns give, for each test, its P value in each sensitivity check (Methods).

Holm-adjusted where the main test is; bold, on the other side of P = 0.05 from the main analysis; –, no such test in the check (a phase not found). Tests within a phase are compared with the phase of the check that overlaps most in time. Each check changes one choice of the main analysis; rows that are themselves checks (Fig. S7F, phases derived without the tested fish, 3-s and 8-s coupling windows) are not repeated in them and are left empty. The table is provided as a separate file (Table_S2.xlsx).

### Supplementary references


**Farnebäck, G.** (2003). Two-Frame Motion Estimation Based on Polynomial Expansion. In *Image Analysis* (ed. Bigun, J.) and Gustavsson, T.), pp. 363–370. Berlin, Heidelberg: Springer Berlin Heidelberg.

**Kröger, R. H. H., Campbell, M. C. W., Fernald, R. D. and Wagner, H.-J.** (1999). Multifocal lenses compensate for chromatic defocus in vertebrate eyes. *Journal of Comparative Physiology A* **184**, 361–369.

**Lucas, B. D. and Kanade, T.** (1981). An Iterative Image Registration Technique with an Application to Stereo Vision. In *Proceedings of the Seventh International Joint Conference on Artificial Intelligence (IJCAI-81)*, pp. 674–678. International Joint Conferences on Artificial Intelligence.

**Marrero Fernández, P. D., Guerrero Peña, F. A., Ing Ren, T. and Leandro, J. J. G.** (2019). Fast and robust multiple ColorChecker detection using deep convolutional neural networks. *Image Vis. Comput.* **81**, 15–24.

**Mathis, A., Mamidanna, P., Cury, K. M., Abe, T., Murthy, V. N., Mathis, M. W. and Bethge, M.** (2018). DeepLabCut: markerless pose estimation of user-defined body parts with deep learning. *Nat. Neurosci.* **21**, 1281–1289.

**Stevens, M., Párraga, C. A., Cuthill, I. C., Partridge, J. C. and Troscianko, T. S.** (2007). Using digital photography to study animal coloration. *Biological Journal of the Linnean Society* **90**, 211–237.
